# Functional sparsity in protein sequence space across scales of molecular organisation

**DOI:** 10.64898/2026.11.28.769893

**Authors:** Haziq Moinudeen, Alp Duygu, Abdurrahman Naeemi

## Abstract

The prevalence of functional proteins in amino-acid sequence space has been the subject of longstanding debate, with experimental estimates differing by many orders of magnitude. Yet the generality of extreme functional sparsity, its dependence on protein length and the extent to which it is alleviated by hierarchical molecular organisation remain poorly characterised. Here we analyse over 2.3 million experimentally characterised variants across 179 proteins, finding that 44.1% exhibit estimated functional fractions at or below 10^−77^, spanning diverse protein families and experimental phenotypes. Multisubstitution landscapes exhibit a predominance of restrictive departures from positional independence across successive sampled mutational depths, while rarity scales approximately proportionally with experimentally assayed sequence length (exponent 1.014; 95% confidence interval 0.917–1.108). Extending our investigation to 216,262 distinct giant protein sequences reveals substantial constructive complexity despite extensive molecular reuse. Human Titin retains 26,569 of its 34,350 residues following composition-aware sequence decomposition, yielding a conditional structural rarity projection of approximately 10^−7773^. Even extensive credit for homologous domain reuse leaves a catalogue of 7,615 residues. Our findings reveal how moderate positional constraints give rise to extraordinary functional sparsity across scales of molecular organisation, placing fundamental constraints on the evolutionary exploration of protein sequence space.

## Introduction

The relationship between amino-acid sequence and protein function is central to understanding the molecular basis of biological diversity. The 20 canonical amino acids give rise to 20^*L*^ possible sequences for a protein of length *L*, such that even a relatively small protein of 100 residues has a theoretical sequence space exceeding 10^130^ possibilities. Within this space, biological proteins occupy sequences compatible with a variety of molecular requirements, including structural stability, molecular recognition, enzymatic catalysis and interactions with the cellular environment. Understanding the extent to which these requirements constrain the permissible amino-acid sequences of proteins is a fundamental problem in molecular and evolutionary biology.

The evolutionary significance of the combinatorial magnitude of protein sequence space was articulated by Salisbury^1^, who questioned whether the number of sequences accessible through mutation over natural history was sufficient to account for the emergence of functional proteins. In response, Maynard Smith^2^ introduced the concept of protein space, in which evolutionary diversification proceeds through successive substitutions connecting functional sequences rather than through independent sampling of the entirety of sequence space. The subsequent development of genotype-network theory extended this framework, examining how the organisation and connectivity of functional sequences influence mutational robustness and the accessibility of novel phenotypes^3;4^. Implicit in these considerations are two related properties of protein sequence space: the proportion of sequences compatible with a particular functional phenotype and the distribution of those sequences relative to one another. Although neither property alone determines evolutionary accessibility, their characterisation provides an empirical basis for investigating the constraints upon protein evolution.

Experimental investigations of the prevalence of functional protein sequences have employed substantially different approaches. Keefe and Szostak^5^ examined a library of approximately 6 *×* 10^12^ polypeptides containing 80 randomised amino-acid residues, from which they isolated four families of ATP-binding proteins. On this basis, they estimated that approximately one in 10^11^ random sequences possessed the capacity to bind ATP. Axe^6^, employing an alternative experimental approach based on the mutational tolerance of a *β*-lactamase domain of approximately 150 residues, estimated the prevalence of sequences adopting a functional enzyme fold to be of the order of one in 10^77^. These estimates differ by approximately 66 orders of magnitude and concern different biochemical phenotypes, sequence lengths and experimental sampling procedures.

An important question arising from these studies is the extent to which their estimates are representative of the sequence constraints associated with protein functionality more generally. Proteins differ considerably in their structural organisation, biochemical activities and physiological roles, and the sequence requirements associated with maintaining these properties need not be equivalent. Moreover, protein functionality is not an intrinsically binary property. Amino-acid substitutions can produce quantitative changes in molecular activity, stability or fitness, such that the estimated proportion of functional sequences depends upon the criterion by which functionality is defined. Experimental estimates obtained from individual proteins therefore provide limited insight into the distribution of functional sequence rarity across proteins, or into the relative contributions of protein length, phenotype and functional threshold to that distribution.

A further question concerns how functional sequence constraints accumulate as proteins increase in length. Although the total number of possible amino-acid sequences increases exponentially with sequence length, the corresponding change in the density of functional sequences depends upon the relationship between protein length and positional tolerance. Longer proteins may accommodate greater sequence variation through an expansion of the permissible amino-acid states at individual positions. Conversely, if positional constraints accumulate without a compensatory increase in tolerance, the fraction of sequences retaining functionality will progressively diminish. Interactions between substitutions introduce a further dimension to this problem, since individually tolerated substitutions may become deleterious in combination, while compensatory interactions may permit combinations that would otherwise be inaccessible^7;8^. The relationship between sequence length, positional tolerance and epistasis is therefore central to understanding the extent of functional sparsity in protein sequence space.

The significance of this relationship becomes particularly apparent in giant proteins, some of which comprise tens of thousands of amino-acid residues. Proteins such as Titin exhibit extensive hierarchical molecular organisation, incorporating recurrent domains and higher-order super-repeat architectures^9^. Canonical sequence length may consequently overstate the extent of distinct molecular specification required to construct such proteins. However, recurrence of a structural architecture does not necessarily entail recurrence of its constituent amino-acid sequences. An important unresolved question is therefore the extent to which giant proteins exploit molecular reuse, how much sequence specification remains after such reuse has been accounted for, and whether the functional sparsity associated with smaller proteins persists at these substantially greater molecular scales.

The emergence of deep mutational scanning has substantially expanded the experimental basis upon which these questions can be investigated. By coupling large-scale mutagenesis with quantitative phenotypic measurements and high-throughput sequencing, deep mutational scanning enables the systematic characterisation of the functional consequences of amino-acid substitutions across protein sequences^10^. These approaches have been employed to investigate diverse molecular properties, including the fitness landscapes of enzymes^11;12^, intracellular protein abundance^13^, molecular recognition^14^ and protein folding thermodynamics^15^. The aggregation and standardisation of these experimental datasets within resources such as ProteinGym^16^ now provide an opportunity to investigate functional sequence constraints across a substantially broader collection of proteins within a common analytical framework.

Here, we develop a protein sequence rarity atlas using deep mutational scanning data from 179 experimentally characterised proteins spanning five phenotype categories: activity, binding, stability, expression and fitness. We employ a position-specific estimation framework to quantify the cumulative sequence constraints associated with the retention of experimentally defined functional phenotypes, expressing these estimates as a rarity exponent, *R* =−log_10_ *P*_functional_. This formulation enables comparisons across proteins and phenotypes whose estimated functional fractions span many orders of magnitude. We examine the sensitivity of these estimates to the definition of functionality, distinguish the contribution of protein length from the density of sequence constraints, and investigate the distribution of these constraints across individual amino-acid positions. We further examine independent *β*-lactamase datasets in the context of the wider atlas, providing a comparative basis for evaluating historical estimates of functional protein rarity.

We subsequently examine departures from positional independence across experimentally characterised multisubstitution landscapes and investigate the scaling of functional rarity with experimentally assayed sequence length. To extend this investigation to the upper extremes of protein length, we undertake a large-scale comparative survey of giant proteins across diverse taxonomic groups, developing a hierarchical sequence decomposition framework to quantify exact constructive complexity and discount detectable molecular reuse. We then examine the implications of the retained sequence catalogues for structural rarity using empirically derived length-scaling relationships.

By integrating experimentally characterised mutational landscapes with comparative protein sequence analysis, the present study seeks to establish the generality, magnitude and determinants of functional sequence sparsity, investigate how such sparsity scales with molecular complexity, and determine the extent to which it is alleviated by hierarchical molecular reuse. Alongside these analyses, we establish an extensive computational resource comprising protein-level rarity estimates, positional constraint landscapes, empirical scaling models, molecular reuse catalogues and reusable computational methods for investigating functional sparsity across protein sequences.^17^

## Results

### Functional sequence rarity across proteins and experimental phenotypes

To examine the distribution of functional sequence rarity across diverse proteins, we analysed deep mutational scanning (DMS) data from ProteinGym^16^. The complete substitution inventory comprised 2,465,767 variant records across 217 assays, of which 207 assays encompassing 2,301,718 variant records met our inclusion criteria. These represented 179 distinct proteins spanning five experimental phenotype categories: biochemical activity (n = 33), binding (n = 10), structural stability (n = 66), expression (n = 11) and organismal fitness (n = 59; Supplementary Tables S1 and S2).

For each protein, we estimated the fraction of amino-acid sequences retaining the experimentally defined functional phenotype by extrapolating position-specific substitution tolerances across the full reference sequence. Functional rarity was expressed as *R* = −log_10_(*P*_functional_), such that each unit increase in R corresponds to a tenfold reduction in the estimated fraction of functional sequences.

Full-length rarity varied considerably across the atlas (Fig. 1a). The median rarity exponent was R = 45.65 (interquartile range (IQR), 17.78–149.66; 95% bootstrap confidence interval (CI), 32.11–85.77), with a strongly right-skewed distribution extending beyond R = 1,000. The 10th and 90th percentiles were 12.60 and 306.44, respectively. The two largest estimates arose from viral replication assays: the hepatitis C virus NS5A scan^18^ (R = 1,611.58) and the Zika virus envelope scan^19^ (R = 1,344.84). These assays covered regions of 86 and 504 residues within polyprotein references of 3,033 and 3,423 residues, respectively. The corresponding regional estimates were 45.53 and 198.14, demonstrating the substantial contribution of extrapolation to the upper tail of the full-length distribution.

**Figure 1:**
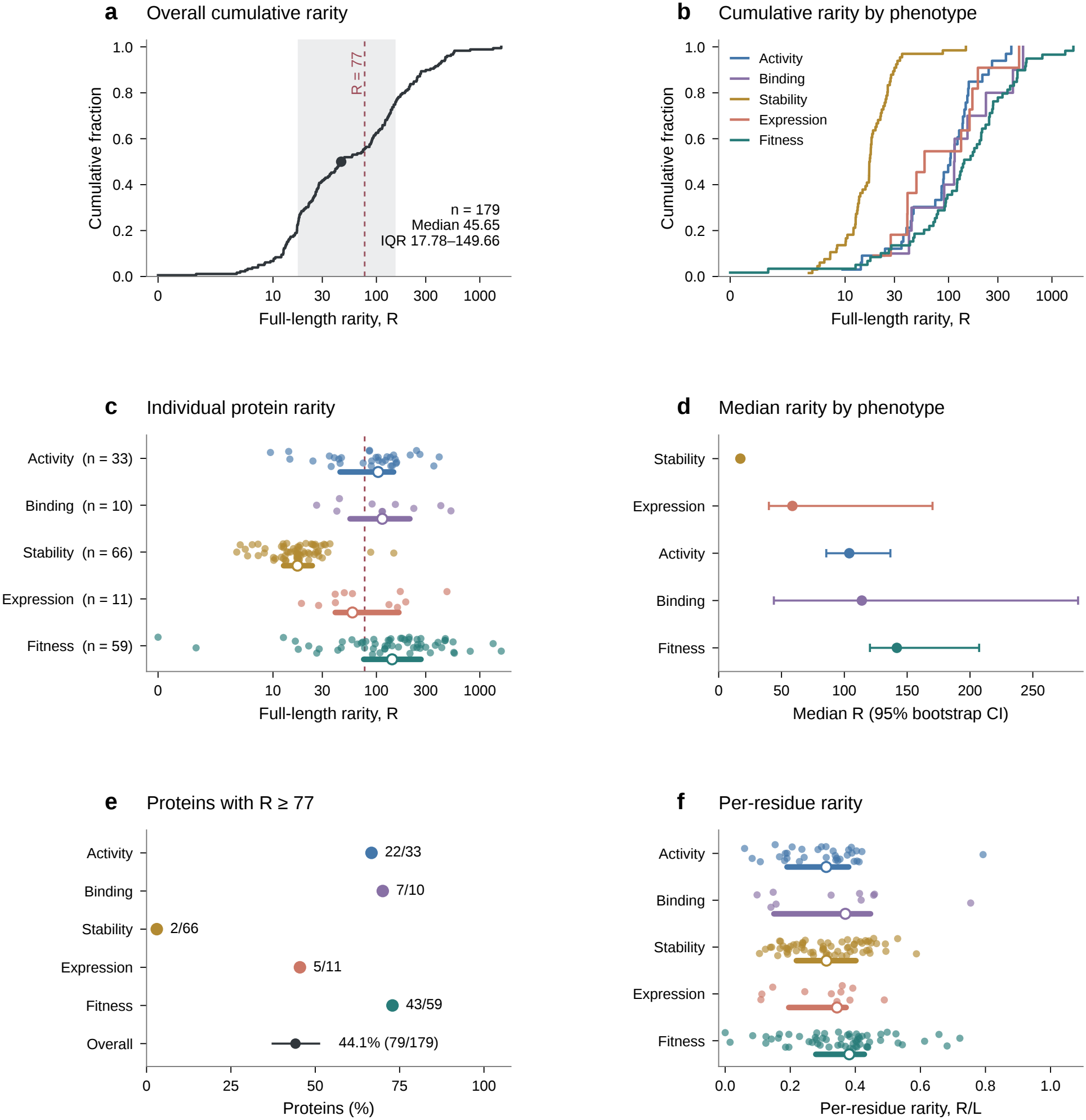
Functional sequence rarity across proteins and experimental phenotypes. **a**, Empirical cumulative distribution of full-reference rarity across 179 representative proteins. The point marks the median (45.65), the shaded band marks the interquartile range (17.78–149.66), and the dashed line marks Axe’s historical reference at R = 77. **b**, Cumulative distributions for each of the five experimental phenotypes on the same rarity scale. **c**, Individual full-reference estimates by phenotype. Dots mark proteins, open circles mark category medians and bars span the interquartile range. The dashed line marks R = 77. **d**, Phenotype-specific medians with 95% protein-bootstrap confidence intervals. **e**, Percentage and count of proteins at or above R = 77 by phenotype. The overall estimate is 79/179 (44.1%), with a 95% Wilson interval. **f**, Individual per-residue rarity estimates, calculated as R/L for each protein at reference length L. Open circles mark medians and bars span the interquartile range. R is the negative base-10 logarithm of the estimated functional sequence fraction. The R axes in a–c are linear from 0 to 10 and logarithmic above 10. Pairwise phenotype comparisons are reported in Supplementary Table S4; the atlas and category summaries are in Supplementary Tables S1–S3.

Across the atlas, 79 of 179 proteins (44.1%; 95% Wilson CI, 37.1–51.5%) exhibited rarity comparable to or exceeding the historical estimate of approximately one functional sequence in 10^77^ reported by Axe^6^ for a *β*-lactamase-derived domain. These proteins were distributed across multiple experimental phenotype categories rather than being confined to a single enzyme family or assay system (Fig. 1c,e; Supplementary Table S3).

Full-length rarity distributions differed substantially between experimental phenotypes (Kruskal–Wallis H(4) = 91.54, P = 6.21*×* 10^−19^, *ε*^2^ = 0.503; Fig. 1b,d). The highest median rarity was observed among fitness assays (R = 141.8; 95% bootstrap CI, 120.37–207.28), followed by binding (R = 113.9; 43.91– 286.02) and biochemical activity (R = 103.9; 85.63–136.66). Expression assays yielded an intermediate median of R = 58.7 (39.95–170.19), whereas stability assays exhibited a markedly lower median of R = 17.3 (15.51–18.47). Pairwise comparisons confirmed that stability-associated rarity was significantly lower than that of every other phenotype category (two-sided Mann–Whitney U tests, all Holm-adjusted P *≤*3.86 *×* 10^−7^; absolute Cliff’s *δ* = 0.827–0.945). No other pairwise comparison remained significant after correction for multiple testing (Supplementary Table S4).

The prevalence of extreme rarity showed a similarly pronounced phenotype dependence (Fig. 1e). Among fitness-associated proteins, 43 of 59 (72.9%; 95% Wilson CI, 60.4– 82.6%) exhibited R*≥* 77, compared with 7 of 10 binding proteins (70.0%; 39.7–89.2%) and 22 of 33 activity-associated proteins (66.7%; 49.6–80.2%). The corresponding proportions were 5 of 11 (45.5%; 21.3–72.0%) for expression and only 2 of 66 (3.0%; 0.8–10.4%) for stability. These differences were strongly supported by the overall contingency analysis (exact fixed-margin test, P = 1.15 *×* 10^−17^; Cramér’s V = 0.645). Fitness, binding and activity together accounted for 72 of the 79 proteins (91.1%) exhibiting extreme estimated rarity.

However, the experimental phenotype categories differed considerably in their reference sequence lengths. The stability category comprised 64 of 66 representatives from the cDNA-display proteolysis study of Tsuboyama et al.^15^, which measured folding thermodynamics in small protein domains ranging from 37 to 72 residues. Median reference lengths were 57.5 residues for stability, compared with 346 for activity, 348 for expression, 406.5 for binding and 498 for fitness (Supplementary Table S9). When rarity was normalised by reference sequence length (R/L), the category medians occupied a substantially narrower range: 0.381 for fitness, 0.369 for binding, 0.344 for expression and 0.311 for both activity and stability (Fig. 1f). Sequence length therefore contributed appreciably to the pronounced separation of the full-length distributions.

Phenotype dependence was also evident within individual proteins. In CYP2C9^20^, the abundance and probe-activity assays yielded comparable full-length rarity estimates of 192.18 and 200.35, respectively, with the latter classified as binding in ProteinGym. Across 473 shared measured positions, the corresponding summed positional contributions were 172.86 and 181.62. Nevertheless, among 4,421 matched substitutions, 1,842 passed both classifications, 415 passed abundance alone, 403 passed probe activity alone and 1,761 passed neither (Supplementary Table S10). Thus, similar aggregate rarity estimates can conceal substantial differences in the identities of tolerated substitutions.

Collectively, these findings establish that extreme estimated functional rarity extends across a diverse collection of proteins and experimentally measured phenotypes, with its magnitude reflecting both the length of the reference sequence and the molecular properties under selection.

### Sensitivity of rarity estimates to functional threshold stringency

The experimental phenotype specifies the property under investigation, whereas the functional threshold determines the degree to which that property must be retained. To examine the influence of threshold stringency independently of phenotype assignment, we recalculated rarity across all 179 proteins using four percentile-based functional thresholds (q10, q25, q50 and q75), alongside the primary classifications supplied by the original DMS datasets (Fig. 2a). The underlying experimental scores include antibiotic resistance in TEM-1 and fluorescence in GFP^7;21^. Percentile thresholds therefore rank substitutions within each assay rather than imposing a common absolute biochemical criterion.

**Figure 2:**
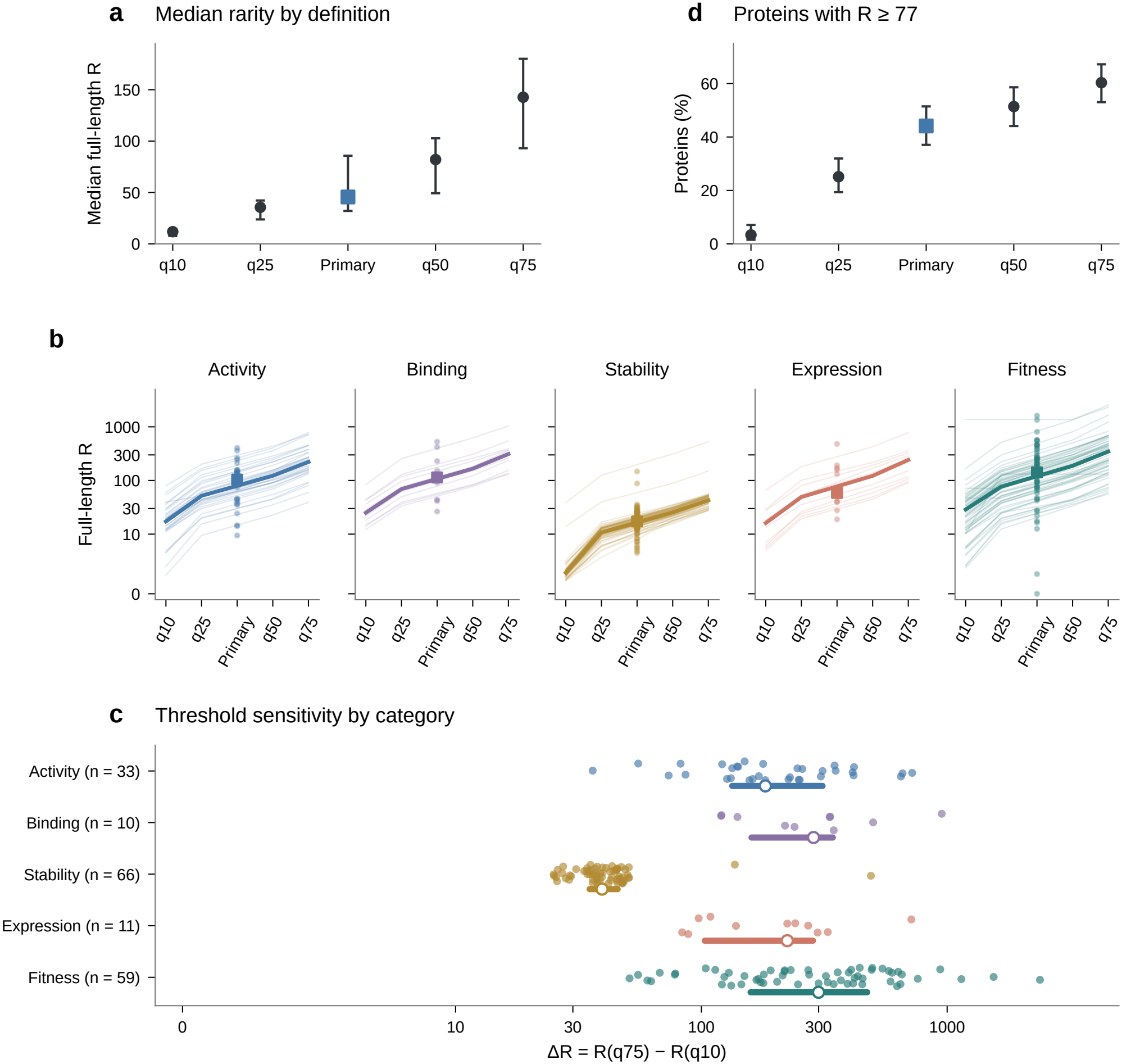
Functional sequence rarity across alternative definitions of function. **a**, Median full-length rarity exponent (R) across 179 proteins under four percentile-based functional definitions (q10, q25, q50 and q75) and the primary functional classifications supplied by the original ProteinGym datasets. Points indicate medians and error bars denote 95% protein-level bootstrap confidence intervals. **b**, Changes in estimated rarity across functional definitions, stratified by experimental phenotype (activity, binding, stability, expression and fitness). Thin lines represent individual proteins, thick lines indicate category medians, and points show individual primary estimates. Percentile-based definitions are connected in increasing order of stringency; primary classifications are displayed separately because they do not represent a common quantitative threshold across assays. **c**, Within-protein differences in rarity between q75 and q10, expressed as Δ*R* = *R*_*q*75_ − *R*_*q*10_. Individual points represent proteins, open circles indicate category medians and horizontal bars indicate interquartile ranges. **d**, Percentage of proteins with R *≥* 77 under each functional definition. Error bars represent 95% Wilson confidence intervals. The rarity reference R= 77 corresponds to an estimated functional sequence fraction of 10^−77^. Rarity axes use a linear scale from 0 to 10 and a logarithmic scale above 10; positions representing functional definitions are categorical. See Supplementary Tables S3 and S5.

Median full-length rarity increased systematically with threshold stringency, from R = 11.86 at q10 (95% bootstrap CI, 7.69–14.39) to R = 35.60 at q25 (23.79–42.23), R = 82.06 at q50 (49.29–102.73) and R = 142.70 at q75 (93.10–180.09). Correspondingly, the proportion of proteins with R*≥* 77 increased from 3.4% (6/179) at q10 to 25.1% (45/179) at q25, 51.4% (92/179) at q50 and 60.3% (108/179) at q75, compared with 44.1% (79/179) under the primary classifications (Fig. 2a,d; Supplementary Tables S3 and S5).

Within-protein comparisons confirmed the magnitude of this dependence. Across the atlas, the median increase between q10 and q75 was ΔR = 131.84 (95% bootstrap CI, 86.18–167.48; paired Wilcoxon signed-rank test, Holm-adjusted P = 3.99 *×* 10^−30^). The magnitude of this change differed across experimental phenotypes (Fig. 2b,c). Median ΔR was 299.74 for fitness, 286.01 for binding, 223.62 for expression and 182.11 for activity, compared with 39.44 for stability.

As with the differences in primary rarity estimates, these disparities were substantially reduced after accounting for reference sequence length. Median ΔR/L was 0.623 for activity, 0.648 for binding, 0.606 for expression, 0.658 for fitness and 0.684 for stability. The smaller absolute threshold sensitivity of stability assays therefore did not persist on a per-residue basis.

Although the estimated density of functional sequences varied substantially with the stringency of functional classification, more than half of the proteins exhibited R *≥* 77 under the intermediate q50 criterion. Extreme estimated sequence sparsity was therefore not restricted to the primary functional classifications supplied by the original experiments.

### Independent *β*-lactamase datasets reproduce extreme functional rarity

To examine the reproducibility of functional rarity estimates in the protein family underlying Axe’s historical analysis, we analysed five independent deep mutational scanning datasets encompassing four assays of TEM-1 *β*-lactamase and one assay of VIM-2 *β*-lactamase. All five experiments measured fitness-associated phenotypes, allowing comparison across independent experimental systems within the same functional category (Fig. 3a; Supplementary Table S6).

**Figure 3:**
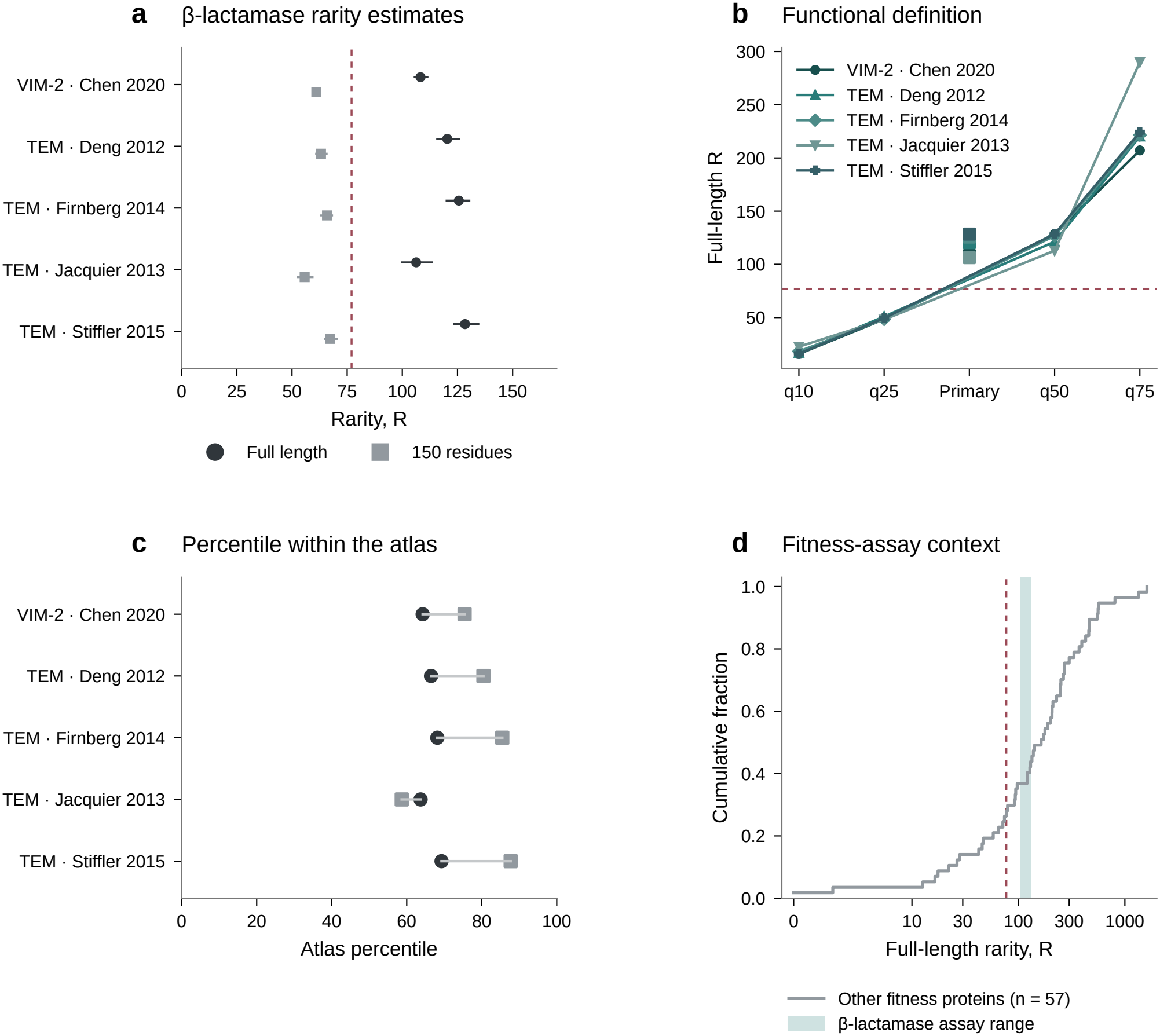
Independent *β*-lactamase assays reproduce extreme functional rarity. **a**, Full-length and length-normalised functional rarity estimates for five independent *β*-lactamase deep mutational scanning assays, comprising four TEM-1 datasets^11;12;21;22^ and one VIM-2 dataset^23^. Points represent rarity estimates and horizontal error bars indicate the stored 95% assay-level uncertainty intervals. Full-length estimates were projected to 150 residues using *R*_150_ = *R*(150*/L*), where L is the reference sequence length; uncertainty interval endpoints were scaled identically. The dashed reference denotes Axe’s historical estimate of R= 77. **b**, Rarity estimates for the five *β*-lactamase assays under alternative functional definitions (q10, q25, q50 and q75), alongside the primary experimental classifications. Connected lines represent the percentile-based definitions, while squares denote primary estimates. Teal shades and marker shapes distinguish individual fitness assays rather than separate phenotype categories. **c**, Empirical percentile ranks of *β*-lactamase rarity estimates within the 179-protein atlas. Full-length estimates are compared with the full-length atlas distribution, whereas 150-residue projections are compared with the equivalently projected atlas. The alternative TEM-1 assays are displayed individually, although only the Deng et al. dataset contributes to the primary TEM-1 protein-level atlas. **d**, Empirical cumulative distribution of full-length rarity among the other 57 primary fitness-associated proteins, with the shaded vertical band indicating the range of estimates obtained from the five *β*-lactamase assays. All five *β*-lactamase datasets were classified as fitness assays. Rarity axes use a linear scale from 0 to 10 and a logarithmic scale above 10. The historical R= 77 reference is shown for comparison with the model-derived estimates. See Supplementary Table S6.

The imported TEM-1 scores comprised the statistical resistance score of Deng et al.^22^, the minimum inhibitory concentration score of Jacquier et al.^21^, the growth-derived linear fitness score of Firnberg et al.^11^ and the growth score at 2,500 *µ*g/mL ampicillin of Stiffler et al.^12^. The VIM-2 dataset used the meropenem resistance condition at 0.031 *µ*g/mL and 37 °C^23^. Each imported score represents a particular experimental readout; percentile reclassification does not constitute a change in antibiotic concentration.

Across the four TEM-1 assays, full-length rarity estimates ranged from R= 106.3 to R= 128.4, with a median of R= 123.0. Individual estimates were R= 106.27 for Jacquier et al.^21^, R= 120.37 for Deng et al.^22^, R= 125.61 for Firnberg et al.^11^ and R= 128.41 for Stiffler et al.^12^. The independent VIM-2 assay of Chen et al.^23^ yielded R= 108.24. Thus, all five *β*-lactamase datasets produced full-length estimates exceeding the historical rarity exponent of R= 77, with the four TEM-1 experiments yielding consistently high estimates despite differences in experimental design and functional classification.

Because Axe’s original estimate concerned an approximately 153-residue *β*-lactamase-derived domain rather than the complete enzyme, we also projected the rarity estimates to a common length of 150 residues (Fig. 3a). The four TEM-1 assays, each representing a 286-residue reference sequence, yielded projected exponents ranging from R= 55.7 to R= 67.3, with a median of R= 64.5. The 266-residue VIM-2 sequence yielded a corresponding projection of R= 61.0. These length-normalised estimates were below the historical R= 77 reference, demonstrating the substantial contribution of sequence length to the difference between the full-length estimates and Axe’s original result.

We next examined the dependence of *β*-lactamase rarity on alternative functional definitions (Fig. 3b). Across the five assays, the q10 estimates ranged from R= 15.79 to R= 22.58, increasing to R= 48.07–50.94 at q25, R= 112.83–128.41 at q50 and R= 207.14–290.10 at q75. The five datasets therefore exhibited closely comparable rarity estimates under the less restrictive q25 definition, with increasing divergence at higher functional thresholds.

To establish how *β*-lactamase compares with the broader protein atlas, we calculated the empirical percentile of each estimate relative to the 179 primary proteins (Fig. 3c). Full-length TEM-1 rarity estimates occupied the 63.7th–69.3rd percentiles, while VIM-2 occupied the 64.3rd percentile. Following projection to 150 residues, the TEM-1 estimates occupied the 58.7th–87.7th percentiles of the equivalently projected atlas, with VIM-2 at the 75.4th percentile. The five full-length *β*-lactamase estimates also fell within the distribution of the other 57 fitness-associated proteins (Fig. 3d), demonstrating that the rarity observed for *β*-lactamase is not exceptional among proteins characterised by fitness assays.

Together, these independent datasets reproduce extreme estimated functional rarity across two *β*-lactamase enzymes and place the historical experimental system within a broader distribution of similarly constrained proteins. The consistency of the TEM-1 estimates, their sensitivity to functional thresholds and their position within the fitness-associated atlas establish *β*-lactamase as a representative example of the widespread functional sparsity observed across the analysed proteins.

### Protein length and positional constraints shape functional sequence rarity

Having established the distribution of functional rarity across experimental phenotypes, we next examined how these estimates relate to protein sequence length and the distribution of functional constraints across individual amino-acid positions. Across the 179-protein atlas, full-length rarity was strongly positively associated with reference sequence length (Spearman *ρ* = 0.896, 95% bootstrap confidence interval (CI), 0.855–0.923; P= 2.96 *×* 10^−64^; Fig. 4a). This relationship extended across the five experimental phenotype categories, with longer proteins generally exhibiting larger rarity exponents.

**Figure 4:**
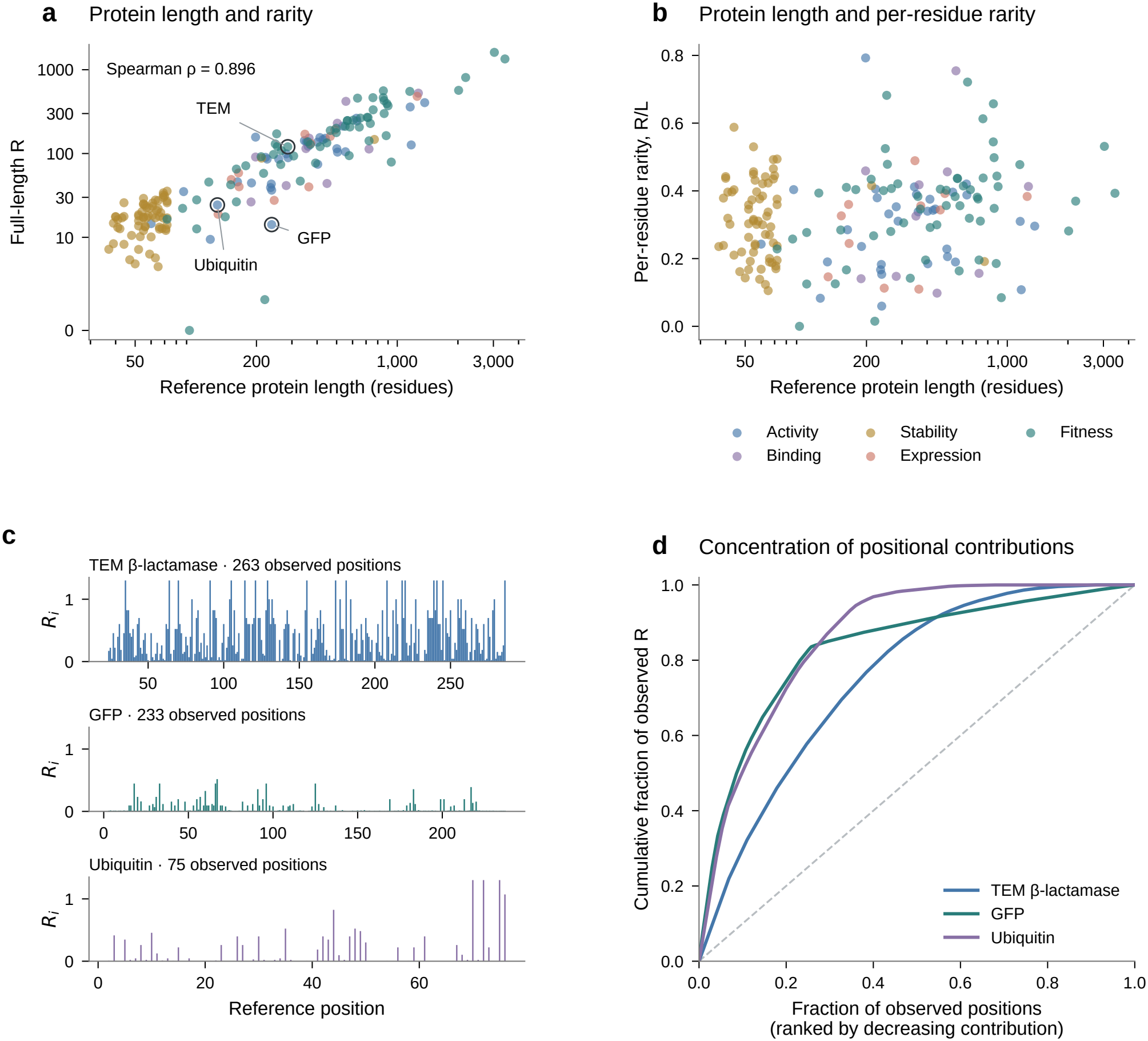
Protein length and the positional distribution of functional constraints. **a**, Relationship between reference protein sequence length (L) and full-length functional rarity exponent (R) across 179 proteins, coloured by primary experimental phenotype category. The association was assessed using Spearman’s rank correlation (*ρ* = 0.896, 95% bootstrap CI, 0.855–0.923; P= 2.96 *×* 10^−64^). TEM-1 *β*-lactamase, green fluorescent protein (GFP) and ubiquitin are highlighted. **b**, Relationship between reference sequence length and per-residue rarity, R/L, calculated individually for each protein (Spearman *ρ* = 0.147, 95% bootstrap CI, 0.001–0.283; P= 0.0497). Sequence-length axes are logarithmic; full-length rarity axes use a linear scale from 0 to 10 and a logarithmic scale above 10. **c**, Position-specific contributions to estimated functional rarity (*R*_*i*_) across experimentally observed amino-acid positions in TEM-1 *β*-lactamase (n= 263), GFP (n= 233) and ubiquitin (n= 75). Positions are displayed using reference sequence numbering, and contributions correspond to the stored position-specific estimates derived from the primary functional classifications. **d**, Cumulative fraction of observed positional rarity accounted for by amino-acid positions ranked in decreasing order of *R*_*i*_. Curves show the cumulative contribution for TEM-1, GFP and ubiquitin; the dashed diagonal represents equal contributions across positions. The highest-contributing 10% of positions accounted for 29.7%, 54.0% and 50.4% of observed rarity in TEM-1, GFP and ubiquitin, respectively. Positional analyses include experimentally observed positions within the assayed regions and are distinct from the extrapolated full-length estimates. See Supplementary Tables S7, S8 and S11.

To distinguish the accumulation of constraints across a sequence from their average magnitude at individual positions, we normalised each protein’s rarity exponent by its reference length, R/L. The association between sequence length and per-residue rarity was substantially weaker (Spearman *ρ* = 0.147, 95% CI, 0.001–0.283; P= 0.0497; Fig. 4b; Supplementary Table S8). Thus, the strong length dependence of full-length rarity largely reflects the accumulation of position-specific constraints across progressively longer sequences, rather than a corresponding increase in the average constraint per residue.

We next examined how individual amino-acid positions contributed to estimated rarity in three experimentally characterised proteins: TEM-1 *β*-lactamase, green fluorescent protein (GFP) and ubiquitin (Fig. 4c). Position-specific contributions, *R*_*i*_, varied considerably along each sequence, revealing heterogeneous distributions of functional constraints. Across 263 observed positions in TEM-1, the summed positional contribution was R= 106.71, with a median contribution of *R*_*i*_= 0.301. The corresponding observed contributions were R= 12.54 across 233 positions in GFP (median *R*_*i*_= 0.0132) and R= 14.06 across 75 positions in ubiquitin (median *R*_*i*_= 0.0223).

Ranking positions by their individual contributions revealed substantial differences in the concentration of functional constraints (Fig. 4d). In TEM-1, the highest-contributing 10% of observed positions accounted for 29.7% of the total observed rarity, increasing to 49.7% for the highest-contributing 20%. The corresponding proportions were considerably greater for GFP (54.0% and 74.4%) and ubiquitin (50.4% and 72.4%). The Gini coefficients of positional contributions were 0.512 for TEM-1, 0.666 for GFP and 0.726 for ubiquitin, indicating progressively greater concentration of estimated functional constraints among subsets of amino-acid positions. In ubiquitin, the highest-contributing 50% of observed positions accounted for 98.8% of the total positional rarity, compared with 90.4% in GFP and 88.3% in TEM-1.

The positional profiles also recovered established molecular determinants of the assayed phenotypes (Supplementary Tables S7 and S11). In the GFP fluorescence scan^7^, chromophore residue G67 had the highest positional contribution (*R*_*i*_ = 0.518; none of four tested substitutions passed), while Y66 and the chromophore maturation residue R96 each contributed 0.447. In the ubiquitin E1 activation scan^24^, V70, R72 and G75 each contributed 1.301, with no passing alternatives among 19 tested substitutions at each site. The terminal G76 contributed 1.071, and I44, a component of the canonical hydrophobic interaction patch, contributed 0.824. In contrast, the TEM-1 catalytic nucleophile (precursor S68, Ambler S70) ranked 88th, contributing 0.523; 18 other positions admitted no tested alternatives. These profiles therefore recover known functional determinants while also revealing constraints distributed beyond individual catalytic or recognition residues.

These findings identify two complementary determinants of estimated functional rarity: the cumulative contribution of constraints across protein length and the heterogeneous distribution of those constraints among individual residues. Although full-length rarity increases strongly with sequence length, the positional analyses demonstrate that functional restrictions are not distributed uniformly across protein sequences. Instead, different proteins exhibit distinct patterns of constraint concentration, with a relatively small subset of positions accounting for a substantial fraction of their estimated functional rarity.

### Restrictive departures from positional independence across multi-substitution landscapes

The estimation of functional sequence rarity from single-substitution measurements assumes that positional tolerances can be combined independently. To examine the validity of this approximation, we analysed 1,612,330 experimentally characterised multi-substitution variant records across 67 assays representing 66 proteins, comparing observed functional retention with that predicted from the product of the tolerances at substituted positions (Supplementary Table S13).

Across all variant records, the position-factorised model predicted functional retention of 70.63%, compared with an observed fraction of 60.79%, corresponding to an overestimation of 9.84 percentage points (Fig. 5a). This discrepancy was substantially reduced when differences in experimental library size were accounted for. Equal weighting of assays yielded predicted and observed fractions of 26.34% and 27.40%, respectively, while equal weighting of proteins yielded 25.87% and 27.08% (mean prediction error, −1.20 percentage points; 95% bootstrap CI, −4.66 to 2.40). Predictions exceeded observed retention in 32 assays and underestimated it in 35, indicating little aggregate directional bias across proteins (Supplementary Fig. S2; Supplementary Table S13).

**Figure 5:**
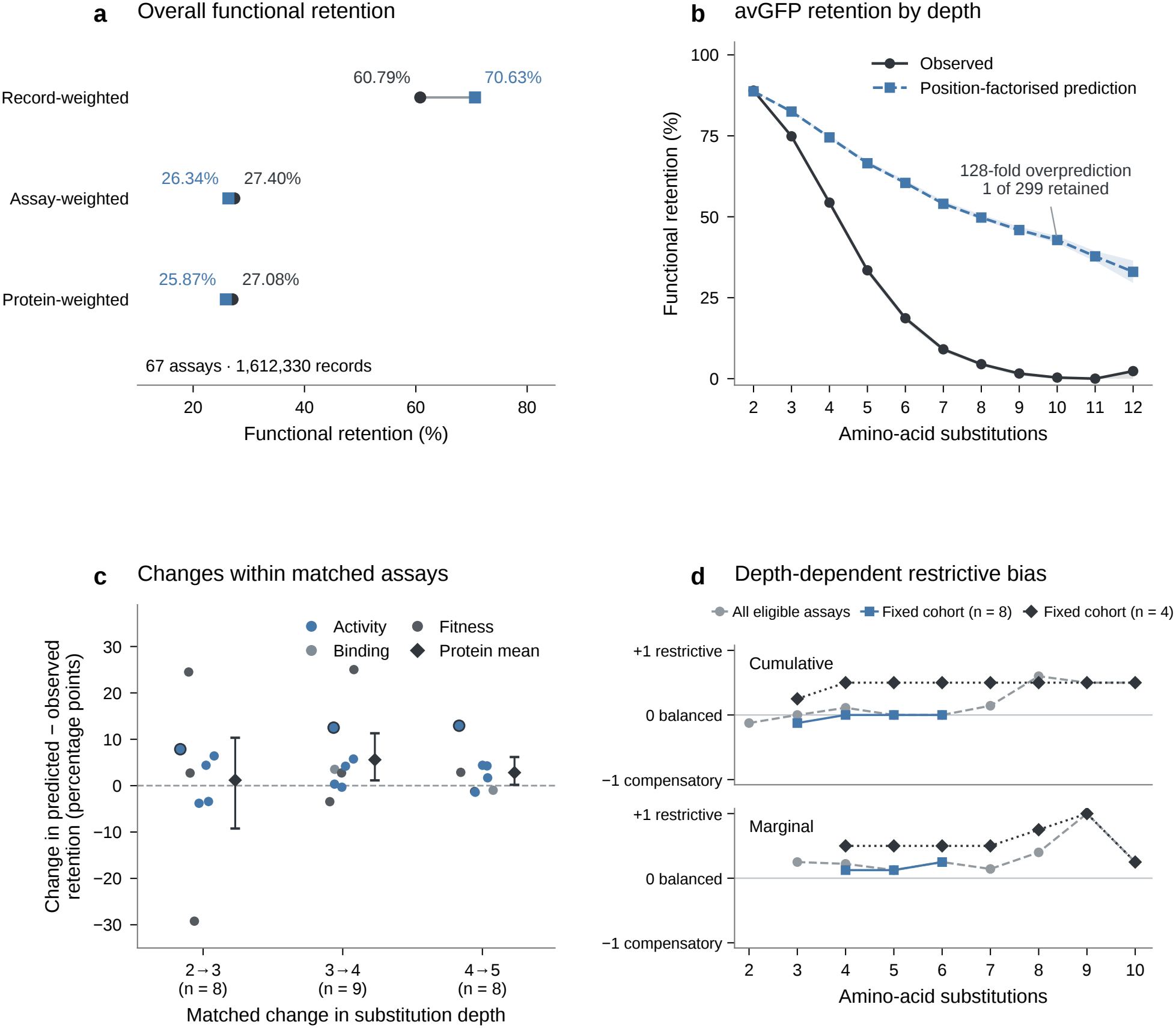
Restrictive departures from positional independence. **a**, Observed and position-factorised predicted functional retention across 1,612,330 scored multi-substitution records from 67 assays and 66 protein keys. Each pair uses record, assay or protein weighting. In the equal-protein comparison the predicted-minus-observed difference was −1.20 percentage points (95% protein-bootstrap interval −4.66 to +2.40). **b**, avGFP retention at depths with at least 25 scored variants. Shading gives site-deletion sensitivity envelopes. At ten substitutions one of 299 variants passed (0.334%); 42.82% were predicted to pass, equivalent to 128-fold overprediction and 2.107 additional log_10_ rarity units. **c**, Individual within-assay changes in predicted minus observed retention (percentage points), with at least 100 scored variants per depth. Diamonds and bars give equal-protein means and 95% protein-bootstrap intervals. **d**, Cumulative Δ*R*(*k*) = log_10_(*P*_pred_*/P*_obs_) and marginal ΔR(k) − ΔR(k − 1), indexed by the later substitution depth. Signed bias equals (*n*_restrictive_ − *n*_compensatory_)*/n*_eligible_. Values within *±* 0.01 log_10_ units, including the endpoints, are neutral and remain in the denominator. +1 indicates entirely restrictive departures, 0 balanced directional bias, and −1 entirely compensatory departures. The grey curve shows all eligible assays, the blue curve the same eight assays at depths 3–6, and the charcoal curve the same four at depths 3–10. The all-eligible cumulative counts at depths 2–10 are 8, 9, 9, 8, 8, 7, 5, 4 and 4. The marginal counts at depths 3–10 are 8, 9, 8, 8, 7, 5, 4 and 4. Gcn4 contributes its comparable low-depth series. Supplementary Fig. S11 and Supplementary Table S20 show fixed-cohort sensitivity, full depth support and censored signs.

However, agreement at the aggregate level concealed substantial departures from independence at increasing mutational distances. In the fluorescence landscape of the Aequorea victoria green fluorescent protein (avGFP)^7^, observed and predicted retention were closely aligned at two substitutions, but progressively diverged at greater substitution depths (Fig. 5b). At ten substitutions, the position-factorised model predicted that 42.82% of variants would retain fluorescence, whereas only one of 299 experimentally characterised variants (0.334%) retained the phenotype. The resulting 128-fold discrepancy corresponds to an additional 2.11 orders of magnitude of functional rarity beyond that predicted from positional independence. A similar departure was observed in the flavin-binding fluorescent protein CreiLOV^25^, for which predicted retention at fourteen substitutions was 62.73%, compared with an observed fraction of 13.21% (21/159 variants) (Supplementary Fig. S5; Supplementary Tables S13 and S14).

To determine whether such discrepancies extended beyond individual proteins, we examined changes in prediction error between consecutive substitution depths within matched assays, requiring at least 100 experimentally characterised variants at each depth. The equal-protein mean increase in predicted-minus-observed retention was 1.18 percentage points between two and three substitutions (n = 8; 95% bootstrap CI, −9.24 to 10.33), 5.59 between three and four substitutions (n = 9; 1.14–11.30), and 2.81 between four and five substitutions (n = 8; 0.18–6.17; Fig. 5c).

We subsequently expressed departures from positional independence in rarity units, defining additional rarity at substitution depth k as

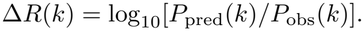

Positive values therefore indicate greater observed rarity than predicted, whereas negative values indicate compensatory departures from the position-factorised expectation. We classified additional rarity above +0.01 log_10_ units as restrictive, below −0.01 as compensatory, and intermediate values as approximately neutral. Signed directional bias was defined as the number of restrictive minus compensatory assays divided by the total number eligible at that depth. Across nine eligible multi-substitution landscapes, cumulative directional bias shifted from −0.125 at two substitutions to +0.50 at ten substitutions, with restrictive departures observed in four of five eligible assays at eight substitutions (Fig. 5d). The marginal change in additional rarity, ΔR(k) −ΔR(k − 1), exhibited a positive directional bias at all eight displayed consecutive-depth comparisons.

Part of the cumulative shift reflected differences in the depths represented across experimental libraries. Between depths six and eight, three compensatory assays left the all-eligible cohort; the fixed five-assay cohort had a bias of +0.60 at both depths. Within the four assays supported throughout depths three to ten, cumulative directional bias increased from +0.25 to +0.50 between three and four substitutions and subsequently remained at +0.50, while median additional rarity increased from 0.008 to 0.219 log_10_ units across the complete interval. Within the eight-assay cohort supported across depths three to six, both cumulative and marginal endpoint bias increased by 0.125, although these changes were driven by one assay and did not establish a statistically significant directional trend (exact paired sign-flip test, P = 1.00) (Supplementary Fig. S11; Supplementary Table S20).

Thus, departures from positional independence were bidirectional across experimentally characterised proteins, but restrictive marginal departures predominated across the displayed mutational-depth comparisons. In individual landscapes, the accumulation of these departures resulted in functional retention more than two orders of magnitude below the position-factorised expectation.

### Functional sequence rarity scales approximately proportionally with protein length

Having examined the accumulation of functional constraints with increasing mutational distance, we next investigated how estimated rarity scales with protein length. An increase in sequence length expands the total sequence space exponentially, but its effect on functional sequence density depends on whether the additional positions are accompanied by a corresponding increase in positional tolerance.

To distinguish experimentally supported length dependence from extrapolation across unassayed regions, we restricted this analysis to the experimentally characterised sequence intervals of proteins with documented natural-reference provenance. Of the 179 original protein representatives, 125 satisfied these criteria, comprising 54 full-length canonical references and 71 naturally derived sequence regions. One six-residue fitness-associated region exhibited zero estimated rarity and was retained in the descriptive analysis and zero-inclusive sensitivity models, leaving 124 positive-rarity observations for the primary scaling analysis.

We modelled the relationship between estimated regional rarity, R, and experimentally assayed length, L, using the power law

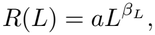

where *β*_*L*_ = 0 corresponds to constant estimated functional sequence density, *β*_*L*_ = 1 to proportional accumulation of rarity and *β*_*L*_ > 1 to superlinear accumulation. Since functional sequence density is given by P = 10^−R^, proportional accumulation of rarity corresponds to an exponential decline in the estimated functional fraction with increasing sequence length.

Across the pooled cohort, estimated rarity scaled with length according to *β*_*L*_ = 1.014 (95% protein-bootstrap CI, 0.917– 1.108; Fig. 6g), with sequence length explaining 79.0% of the variation in log-transformed regional rarity. The constant-density hypothesis was rejected (P = 5.70 *×* 10^−42^), whereas the estimated scaling exponent did not differ significantly from unity (P = 0.772) (Supplementary Fig. S14; Supplementary Table S16).

**Figure 6:**
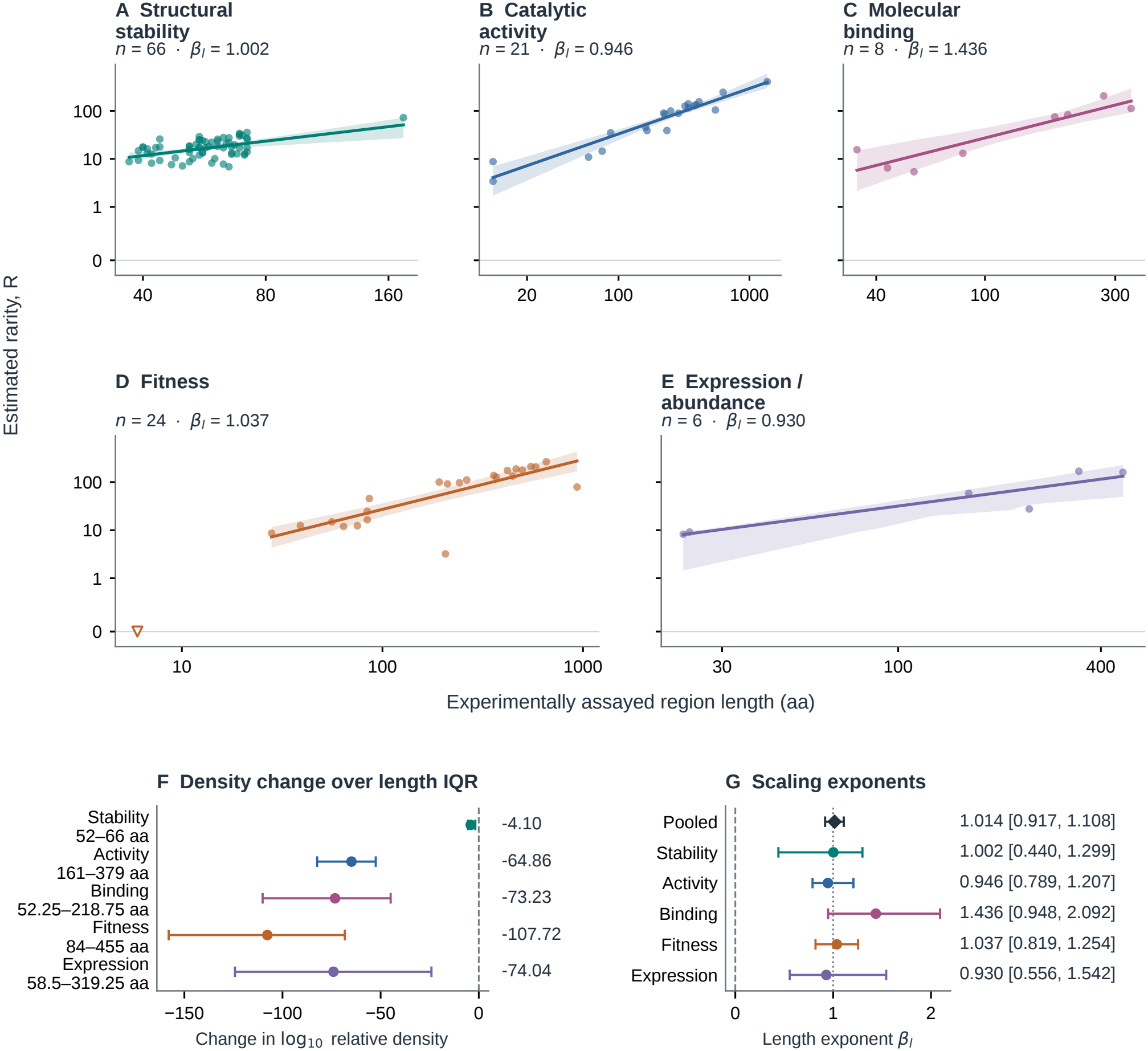
Estimated functional rarity scales approximately proportionally with experimentally assayed length. **a–e**, Rarity (R =−log_10_P) against experimentally assayed length for stability, catalytic activity, molecular binding, fitness and expression or abundance. The natural-reference group includes 54 full-length and 71 regional references. Filled dots denote the 124 positive-rarity observations for the log-power analysis. A triangle marks the additional fitness observation with zero rarity, included in the zero-inclusive sensitivity. Fitted curves and pointwise 95% protein-bootstrap bands span their respective positive-fit length supports. The ordinate has a linear range from zero to one and a logarithmic range above one. **f**, Change in log_10_ estimated density between each phenotype’s own lower and upper length quartiles, with paired bootstrap intervals. Each point represents a different length contrast. **g**, Pooled and phenotype-specific exponents with 95% protein-bootstrap intervals. *β* = 0 denotes constant fitted rarity and *β* = 1 proportional accumulation. See Supplementary Figs. S14 and S15 and Supplementary Table S16.

Positive scaling was independently observed across all five experimental phenotype categories (Fig. 6a–e). The estimated exponents were 1.002 for structural stability (n = 66; 95% CI, 0.440–1.299), 0.946 for catalytic activity (n = 21; 0.789–1.207), 1.436 for molecular binding (n = 8; 0.948–2.092), 1.037 for fitness (n = 23; 0.819–1.254), and 0.930 for expression or abundance (n = 6; 0.556–1.542). All five confidence intervals excluded constant density while encompassing proportional rarity accumulation. Consistent with these findings, the proportional model achieved the lowest corrected Akaike information criterion among six candidate scaling functions in the pooled analysis (AICc = −171.17, compared with −169.16 for the unrestricted power law and 64.17 for the constant-density model), and marginally improved leave-one-study-out predictive performance relative to the unrestricted power law.

The scaling relationship was also evident in the structural stability cohort, despite its comparatively narrow length distribution of 37–174 residues. Here, estimated rarity followed

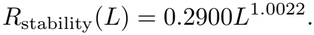

Across the interquartile length interval of this cohort, from 52 to 66 residues, the fitted relationship predicted an increase in rarity of 4.10 log_10_ units (95% CI, 1.76–5.47), corresponding to an approximately 12,700-fold reduction in estimated sequence density over an increase of fourteen amino acids (Fig. 6f).

Substantially larger density contrasts were observed across the broader length distributions of the remaining phenotypes. Between the respective lower and upper length quartiles, estimated sequence density declined by 64.86 orders of magnitude for catalytic activity (161–379 residues), 73.23 for binding (52.25–218.75 residues), 107.72 for fitness (84–455 residues), and 74.04 for expression or abundance (58.5–319.25 residues). These contrasts quantify changes across the observed phenotype-specific length distributions rather than equivalent increments in protein length.

For functional sequence density to remain constant as proteins increase in length, mean positional rarity would necessarily decline inversely with length. Expressed in terms of the effective amino acid alphabet, this would require progressively greater geometric mean positional tolerance. In the structural stability cohort, the fitted effective alphabet at 66 residues was approximately 10.2 amino acids per position, compared with the 11.2 required to maintain the estimated density at the median length of 57 residues (Supplementary Fig. S15; Supplementary Table S16). Such compensatory increases in positional tolerance were not observed at the magnitude required to maintain constant sequence density.

These results establish a consistent length dependence of estimated functional rarity across experimentally characterised proteins. Although the absolute number of phenotype-retaining sequences can increase with length, the approximately proportional accumulation of rarity indicates that this increase does not keep pace with the expansion of the surrounding sequence space.

### Giant proteins retain substantial sequence complexity despite hierarchical molecular reuse

An important consideration in extending the observed length–rarity relationship to larger proteins is that protein sequences are frequently constructed from recurrent molecular components. Repeated domains, tandem duplications and higher-order superstructures may substantially reduce the effective sequence specification associated with a protein relative to its canonical length. To quantify this reduction, we developed an assembly-inspired decomposition^26;27^ that distinguishes exact sequence reuse from reuse of related molecular components.

We screened 11,283,178 RefSeq^28^ protein records across 1,000 proteomes representing 1,000 species from eight taxonomic sampling strata, spanning bacteria, archaea and diverse eukaryotic lineages (Fig. 7a). Following sequence-quality filtering, 245,649 records contained at least 2,000 amino acids, representing 216,262 exact-unique sequences. A further 3,999 length-stratified background sequences and eight reviewed human giant proteins were included for comparative analysis (Supplementary Table S17).

**Figure 7:**
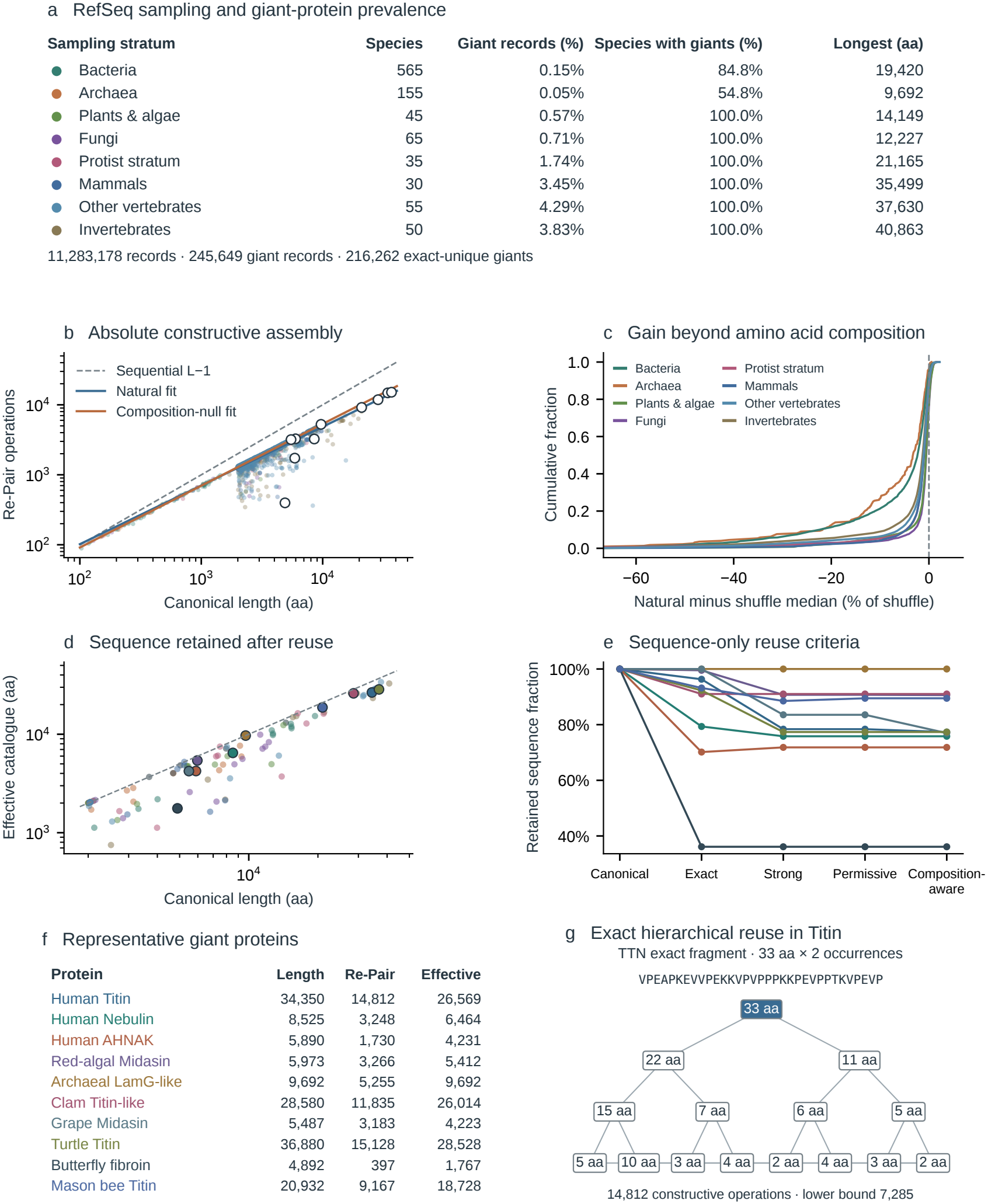
Giant proteins retain substantial sequence specification after detectable reuse. **a**, Eight operational RefSeq sampling strata. Giant-record prevalence uses the number of eligible giant records (*≥* 2,000 aa) divided by screened records. Species prevalence uses the fraction of sampled species with at least one retained giant. Longest values are observed maxima in the admitted screen, including predicted RefSeq models. **b**, Canonical length, sequential L − 1 cost, and Re-Pair constructive cost for the locked deterministic display sample, with natural and composition-shuffle log-power fits. Circles identify the ten synthesis examples. The lossless grammar gives a constructive upper bound. **c**, Cumulative distributions of natural cost minus median exact-composition shuffle cost, expressed relative to the shuffle median. **d**, Canonical and updated effective lengths for the 115 detailed cases. The dashed line indicates full retention. Coloured markers identify the ten examples in f. **e**, Retained fraction across canonical, suffix-array exact (minimum 10-aa disjoint spans), strong, permissive and composition-aware sequence-only criteria. The three approximate cutoffs are .05, .10 and .20 on the maximum empirical tail probability across five nulls. Partitions are computed independently; heuristic assignments need not yield monotonic trajectories. **f**, Canonical and effective counts in residues and original Re-Pair cost in operations. **g**, The verified 33-residue fragment reused twice in Titin and three levels of ordered rule dependencies. The full grammar provides a constructive upper bound of 14,812 operations; the distinct-substring lower bound is 7,285. See Supplementary Tables S17 and S21.

Giant proteins accounted for 0.05% of screened archaeal records and 0.15% of bacterial records, compared with 0.71% of fungal records, 1.74% of protist records and 4.29% of non-mammalian vertebrate records. Nevertheless, at least one giant protein was identified in 54.8% of sampled archaeal species, 84.8% of bacterial species and all sampled eukaryotic species. The largest bacterial and archaeal records contained 19,420 and 9,692 residues, respectively, while the largest sequence in the screen was a 40,863-residue invertebrate record.

We first quantified exact molecular reuse by constructing lossless hierarchical sequence grammars in which previously assembled amino acid fragments could be reused in subsequent binary concatenation operations. Under this construction model, a sequence of length L requires L − 1 sequential operations in the absence of reuse. Absolute constructive assembly cost increased with length, although natural sequences and composition-matched shuffled controls exhibited sublinear scaling, with fitted exponents of 0.839 and 0.883, respectively (Fig. 7b). Natural assembly costs were below the median of three composition-matched shuffles in 87.19% of exact-unique giant proteins, with a median reduction of 1.08%. Substantial differences among individual proteins revealed the contribution of sequence organisation beyond amino acid composition alone (Fig. 7c; Supplementary Figs. S16 and S17; Supplementary Table S17).

Human Titin, despite its extensive modular repetition, required 14,812 operations in the recovered Re-Pair grammar^29^ for its 34,350-residue sequence. The largest exactly reused fragment in this grammar contained 33 residues and occurred twice (Fig. 7g). Distinct-substring complexity established a mathematical lower bound of 7,285 operations, placing the minimum exact assembly cost within the interval

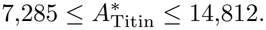

Thus, even under unrestricted reuse of previously constructed fragments, at least 7,285 binary concatenations are required to construct the exact Titin sequence under the specified assembly model (Supplementary Figs. S18 and S19).

Comparable construction requirements were observed in other giant proteins. A predicted 36,880-residue Titin isoform from the Chinese soft-shelled turtle (Pelodiscus sinensis) exhibited a constructive cost of 15,128 operations and a lower bound of 7,387, while a 28,580-residue clam Titin-like protein exhibited corresponding values of 11,835 and 5,874. By contrast, the 4,892-residue butterfly fibroin heavy chain-like protein could be reconstructed in 397 operations, with a lower bound of 179 (Fig. 7f; Supplementary Table S17).

Exact sequence identity, however, represents only one form of molecular reuse. Duplicated components may diverge while retaining common structural or functional properties. We therefore applied an annotation-independent decomposition based on maximal exact repeats and multiscale local sequence similarity to 115 selected giant proteins. Nonoverlapping representative sequences and residual literal segments constituted the effective catalogue, while admitted redundant copies were credited to reuse. The most permissive sequence-only criterion used a maximum empirical tail probability of 0.20 across five whole-protein randomisation schemes (Fig. 7d,e).

To assess the improvement over the original fixed-window search and greedy assignment, we compared the two pipelines on 840 matched held-out positive synthetic sequences. At least one planted repeat pair was discovered in 777 cases (92.5%) under the expanded four-null search, compared with 702 (83.6%) under the original procedure. After statistical acceptance, the corresponding counts were 712 and 594; after nonoverlapping assignment, 698 (83.1%) and 420 (50.0%). Residue-level credit recall increased from 62.23% to 83.75%, and precision from 62.58% to 72.44%. These improvements did not eliminate spurious credits, particularly in backgrounds containing recurrent short motifs (Supplementary Fig. S20; Supplementary Table S21).

An independent paired calibration benchmark of 220 sequences showed that incorporating a motif-preserving fifth null reduced mean credited sequence in short-motif negative controls from 24.93% to 3.23% (20 sequences; paired bootstrap interval for the change, −24.83 to −18.24 percentage points). Adding an unmasked 128-residue block null instead yielded 24.79% mean credit. Across the five positive conditions (100 sequences), no change in assigned-pair recovery was observed. The five-null procedure satisfied the specified selection criteria and was used for all subsequent principal sequence-only catalogues (Supplementary Fig. S22; Supplementary Table S21).

Across the 115 detailed cases, the median effective catalogue retained 81.96% of canonical length (range, 24.05–100%) (Supplementary Table S17). Butterfly fibroin retained 1,767 of 4,892 residues (36.1%), human AHNAK retained 4,231 of 5,890 (71.8%), and Nebulin retained 6,464 of 8,525 (75.8%). By contrast, human Titin retained 26,569 of 34,350 residues (77.3%), turtle Titin retained 28,528 of 36,880 (77.4%), clam Titin-like protein retained 26,014 of 28,580 (91.0%), and mason bee Titin retained 18,728 of 20,932 residues (89.5%; Fig. 7f).

Substantial residual sequence specification was also identified outside animal lineages. A 9,692-residue LamG-like protein from Candidatus Lokiarchaeum ossiferum (WP_457917933.1) required 5,255 constructive operations, with a distinct-substring lower bound of 3,001, and retained its complete length under the implemented sequence-only catalogue criteria. Midasin proteins from red algae and grapevine retained effective catalogues of 5,412 and 4,223 residues, respectively.

The sequence-only search identifies detectable reuse rather than all structural or evolutionary homology. In an independent high-effort stress test of ten 40,000-residue sequences, planted repeat pairs were discovered in all ten and accepted in nine. Assignment recovered four of five planted targets in heterogeneous backgrounds but none of the five in repeat-rich natural backgrounds, where competing intervals were abundant. A larger constrained-optimisation sensitivity increased total credit in five sequences without improving planted-pair recovery. Thus, the effective length remains conditional on the search, null models and coordinate assignment; no global optimality is implied (Supplementary Fig. S22; Supplementary Table S21). All principal reconstructions were lossless, and nonhuman example sequences were matched to versioned RefSeq records; this establishes provenance rather than experimental confirmation of the predicted full-length proteins.

These analyses reveal substantial heterogeneity in how giant proteins exploit exact and detectable sequence reuse. Although some large proteins can be represented by markedly reduced catalogues, others retain thousands to tens of thousands of residues under the evaluated sequence-only criteria.

### Residual structural rarity following detectable molecular sequence reuse

To investigate the implications of molecular reuse for functional sequence rarity, we selected ten representative giant proteins spanning contrasting molecular architectures and taxonomic groups. Canonical feature annotations and sequence-detected reuse were represented as separate coordinate tracks, with every residue assigned to a retained representative, a retained literal segment or a credited copy (Fig. 8a,b). The first two categories together define the effective sequence catalogue (Supplementary Table S19).

**Figure 8:**
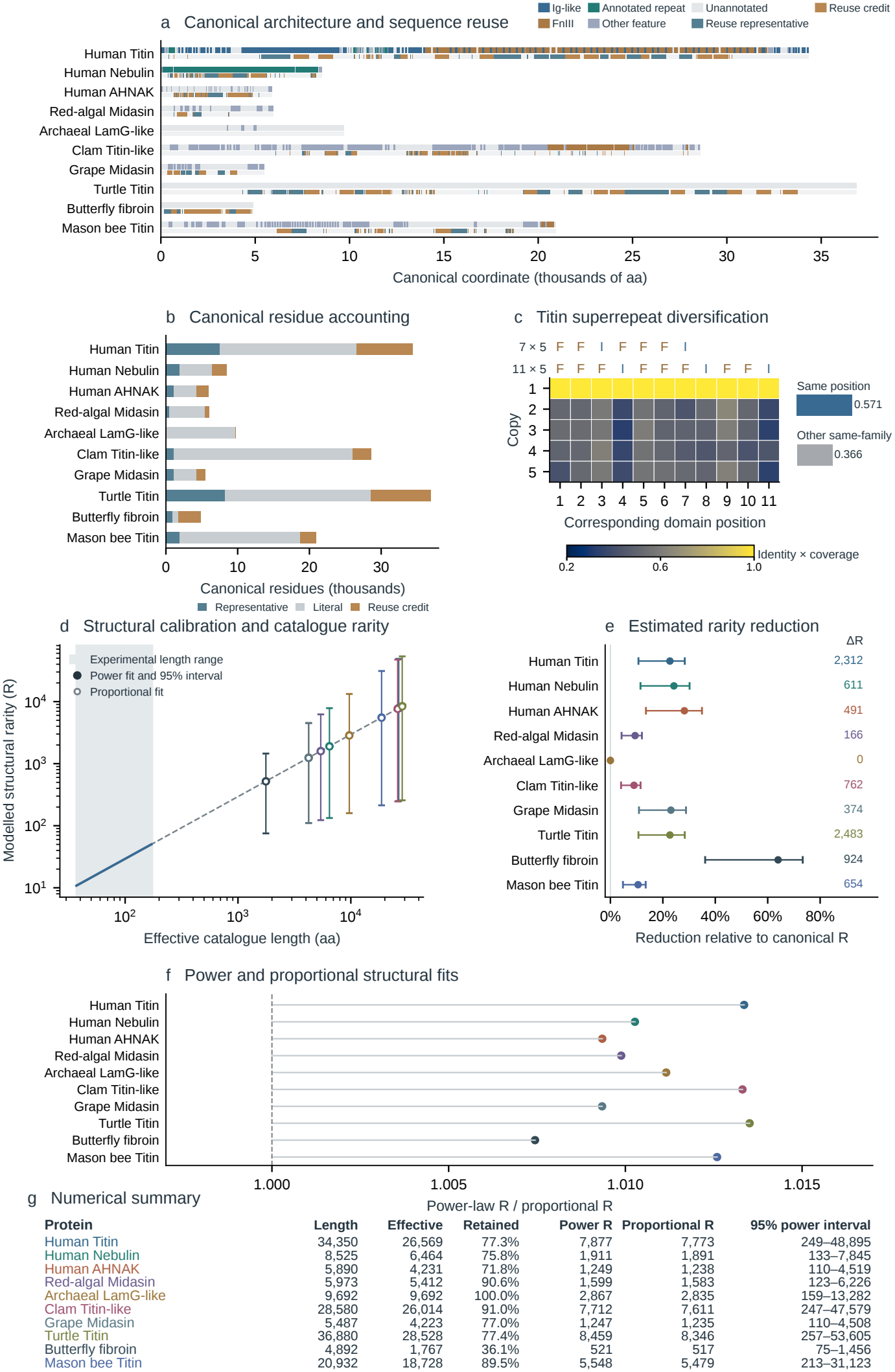
Conditional residual structural rarity after detectable sequence reuse. **a**, Absolute canonical coordinates for ten representatives. The upper track shows the locked reviewed human or sequence-matched RefSeq annotations. The lower track shows the updated sequence-only representatives and credited copies, with residual literals in light grey. **b**, Nonoverlapping allocation to representatives, retained literals and credited copies. Representatives and literals make up the effective catalogue. **c**, Locked five-copy seven- and eleven-domain Titin patterns (I, Ig-like; F, fibronectin type III). The heatmap compares corresponding positions of the eleven-domain run with copy one. Bars compare phase-matched and alternative same-family positions across different copies using aligned identity *×* minimum bilateral coverage. **d**, Power-law estimates with 95% paired calibration intervals and proportional estimates as open symbols. Blue and shading indicate experimental support (37–174 aa). The dashed continuation is extrapolation. **e**, Fractional model rarity reduction and absolute ΔR at right, with paired-calibration percentile bounds on fractional reduction. **f**, Ratio of power-law to proportional R at the updated effective length. **g**, Canonical length, effective length, retained fraction, estimates from both models and power-law intervals for the ten examples. Both models and all calibration draws remain frozen. The intervals propagate calibration parameters conditional on fixed lengths. Repeat-discovery, choice of coordinate representation, and extrapolation uncertainty are outside those intervals. See Supplementary Tables S18 and S19.

Human Titin provides a particularly informative example because of its extensively characterised arrangement of immunoglobulin-like and fibronectin type III domains^9^. Its canonical sequence contained 318 nonoverlapping annotated modules, of which 317 were sequence-distinct. At a higher architectural level, the domain sequence contained recurrent seven- and eleven-domain motifs, each repeated five consecutive times. The eleven-domain superrepeat encompassed 55 domain positions across residues 21,006–26,410 (Fig. 8c; Supplementary Fig. S25).

Despite conservation of the domain ordering, corresponding positions within successive superrepeats exhibited substantial amino acid sequence diversification. Corresponding domains shared a mean aligned sequence identity of 50.63% with those of the first copy, excluding self-comparisons. Across pairs of different superrepeat copies, coverage-weighted identity was 0.571 for corresponding domain positions (110 pairs), compared with 0.366 for alternative positions within the same domain families (620 pairs). The difference was supported by a blocked permutation test (P = 1/2,001) and remained positive when individual copies were excluded (difference, 0.184–0.255; Supplementary Fig. S26; Supplementary Table S19). Hierarchical repetition thus preserved domain ordering and phase-specific sequence similarity without reproducing identical amino acid sequences.

Titin’s effective catalogue decreased from 34,350 residues to 33,084 under exact segment reuse, 26,923 under both the strong and permissive criteria, and 26,569 under the composition-aware criterion. The final catalogue comprised 7,553 representative residues and 19,016 literal residues, with 7,781 residues credited to reuse (Fig. 8a,b). The expanded four-null search had retained 24,740 residues, whereas the original sequence-only analysis retained 32,589 (Supplementary Fig. S21; Supplementary Table S21). These alternative partitions illustrate the consequences of discovery, statistical calibration and assignment rather than providing a single nested series of sensitivity limits.

To assess the effect of more remote domain recurrence, we separately credited full annotated modules with independent sequence or topology support under the architecture-aware scenario. This more generous representation retained 7,615 residues in Titin and 1,381 in Nebulin. In held-out profile searches, 44 of 44 Titin fibronectin type III modules and 48 of 49 immunoglobulin-like modules were recovered. These results support extensive homologous reuse beyond the principal sequence-only catalogue (Supplementary Fig. S29; Supplementary Table S21). The architecture-aware scenario discounts divergent full domains but requires additional edit and order information for exact reconstruction and does not enter the principal estimates in Fig. 8.

We next applied the empirical structural stability scaling relationship established in Figure 6 to the complete effective sequence catalogue. Structural stability was selected as the calibration phenotype because it addresses a property of folded protein organisation without requiring specification of a particular catalytic activity, binding partner or organismal fitness phenotype. The unrestricted power-law and separately fitted proportional models were

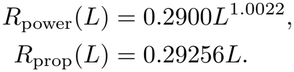

Both models were fitted over experimentally assayed lengths of 37–174 residues. Their application to giant-protein catalogues is an explicit extrapolation of reference-specific structural rarity, conditional on transfer of the fitted relationship to the retained residues (Fig. 8d).

Across the ten representative proteins, modelled rarity following the most permissive five-null sequence-only decomposition ranged from 520.80 to 8,458.94 log_10_ units (Fig. 8d,g). Human Titin’s retained catalogue of 26,569 residues yielded a power-law estimate of 7,876.86 (95% paired-parameter bootstrap interval, 248.96–48,894.60), corresponding to a modelled retention fraction of 10^−7,876.86^. Turtle Titin yielded 8,458.94 (256.88–53,605.01), clam Titin-like protein 7,711.97 (246.66–47,579.40), and mason bee Titin 5,548.06 (213.19– 31,122.88). The archaeal LamG-like protein yielded 2,867.12 (159.36–13,282.44), while butterfly fibroin yielded 520.80 (75.18–1,456.10) (Supplementary Fig. S30; Supplementary Table S18).

To isolate the effect of sequence reuse from the fitted constraint relationship, we compared estimates evaluated at canonical and effective lengths, using the same parameter pair within each of 2,500 bootstrap draws. For Titin, estimated rarity declined from 10,189.33 to 7,876.86, a reduction of 2,312.47 log_10_ units, while retaining 77.31% of the original modelled rarity (Fig. 8e; Supplementary Table S18). In contrast, butterfly fibroin exhibited a reduction of 924.23 units, from 1,445.03 to 520.80, retaining 36.04% of its canonical estimate. Nebulin and AHNAK exhibited intermediate reductions of 610.66 and 491.14 units, respectively. No reduction was assigned to the archaeal LamG-like sequence because no residue credit was recovered by the implemented catalogue search.

Given the approximately proportional relationship observed in Figure 6, we compared the unrestricted power-law estimates with those from a model fitted with the exponent fixed to unity. The proportional model had the lowest corrected Akaike information criterion and study-held-out prediction error in the structural stability cohort (AICc, −119.21 versus −117.01 for the unrestricted power law; log RMSE, 0.388 versus 0.490). Its estimates for all ten giant-protein catalogues were within approximately 1.4% of the unrestricted power-law estimates (Fig. 8f). For Titin, the proportional estimate was 7,773.01 (95% bootstrap interval, 7,052.68–8,549.53), compared with 7,876.86 under the power law. Under the separate architecture-aware representation of 7,615 residues, the proportional estimate remained approximately 2,228 log_10_ units (Supplementary Table S18).

Although the power-law calibration intervals widened substantially at giant-protein lengths, their lower endpoints remained large under the fitted model. In human Titin and turtle Titin, these corresponded to modelled retention fractions of approximately 10^−249^ and 10^−257^, respectively. These intervals propagate uncertainty in the fitted parameters; they do not include uncertainty arising from transfer of the relationship beyond the experimentally assayed length range or from undetected molecular reuse.

Thus, sequence reuse reduced modelled rarity to markedly different extents across molecular architectures. In the giant proteins retaining most of their canonical residues, the central estimates remained large under both fitted calibration models. The residual rarity estimates describe the consequences of the empirical scaling relationship applied to the retained catalogue, rather than directly measured whole-protein functional fractions.

## Discussion

### Generality of extreme protein sequence rarity

Across 179 proteins drawn from the ProteinGym substitution benchmark^16^, estimated functional fractions at or below Axe’s historical figure of 10^−77^ were common: 79 proteins (44.1%) reached *R≥* 77 under the primary labels (Fig. 1e; Supplementary Tables S1–S3). Rather than requiring an exceptional degree of intolerance at individual positions, exponents of this magnitude can arise from moderate constraints accumulated across an ordinary enzyme-length sequence. The much stronger association of full-length rarity than per-residue rarity with length (*ρ* = 0.896 versus 0.147; Fig. 4a,b; Supplementary Table S8) supports this interpretation. Median *R/L* ranged from 0.31 to 0.38 across the five experimental phenotypes (Fig. 1f). A per-residue value of 0.3 corresponds to a geometric mean of approximately half of the 20 amino-acid states being accepted at each position; at this level, a protein of 256 residues already gives *R ≈* 77.

The five independent *β*-lactamase scans place the experimental system studied by Axe within the broader distribution of similarly constrained proteins^11;12;21–23^. After projection to 150 residues, their estimates (55.7–67.3) remain below Axe’s estimate of 77, but occupy the 58.7th–87.7th percentiles of the equivalently scaled atlas (Fig. 3a,c; Supplementary Table S6). The remaining gap is smaller than the change produced within the same assays by moving the functional cutoff from q25 to q50, even after length normalisation. The historical estimate was obtained for a domain of about 150 residues using a different experimental and extrapolation procedure^6^. The central result is not exact numerical agreement with Axe, but the recurrence of comparable magnitudes of sparsity across diverse experimental systems. The atlas establishes that the extreme estimates historically associated with *β*-lactamase are not peculiar to that enzyme.

Extreme estimated sparsity recurred under both the supplied primary classifications and the median percentile threshold; relaxing the criterion to q10 reduced the proportion reaching *R ≥* 77 to 3.4% (Fig. 2; Supplementary Tables S3 and S5). The measured phenotype and the stringency with which it must be retained are distinct determinants of estimated rarity. Percentile thresholds rank substitutions within an assay rather than imposing a common absolute biochemical level. The recurrence of extreme rarity under both the primary classifications and q50 therefore establishes that the result is not contingent on a single choice of functional threshold.

### Molecular recognition and the operational definition of binding

Binding assays warrant particular consideration because of the broader conclusions drawn from early random-sequence selection experiments. Keefe and Szostak^5^ isolated four families of ATP-binding polypeptides from a library of 6 *×* 10^12^ sequences containing 80 randomised amino-acid residues. From the recovery of these families they estimated the frequency of comparable ATP-binding activity at approximately 10^−11^ and extended this estimate to the prevalence and stochastic discovery of functional proteins more generally. It is this extension, rather than the recovery of ATP-binding sequences itself, that is problematic.

A fundamental distinction must be drawn between detectable molecular association and structurally organised molecular recognition. The former requires an interaction sufficient to pass a selection criterion; the latter, as exemplified by folded protein receptors and enzymes, depends upon the spatial arrangement of chemically complementary residues within a molecular architecture. The original selection of Keefe and Szostak^5^ employed retention on immobilised ATP and displacement with soluble ATP. Although the study investigated binding specificity and affinity, the selection did not require demonstration of a defined tertiary structure or a geometrically characterised binding pocket in each founding sequence. Only 5–15% of the displayed molecules prepared from the initially selected clones passed the binding and elution procedure. This figure measures the binding-competent fraction under those conditions, not the fraction of molecules possessing a particular fold. The frequency of recoverable ATP-binding sequences therefore does not establish the frequency of structurally competent recognition architectures.

The distinction becomes particularly apparent in the subsequent structural studies. The ADP-binding pocket characterised crystallographically by Lo Surdo et al.^30^ belonged to clone 18-19, an evolved derivative rather than an unmodified founding isolate. Mansy et al.^31^ traced 12 amino-acid substitutions between the low-affinity ancestral sequence and the folding-optimised derivative and investigated their contributions to affinity, solubility and thermal stability. The latter study establishes that the initial recognition activity could be elaborated into a well-folded, high-affinity protein. It does not retrospectively establish that the optimised architecture was present in the original library at the estimated frequency. The recovery of an evolutionary precursor and the recovery of a structurally optimised molecular recognition system are different experimental achievements.

The present atlas quantifies the sequence constraints associated with binding-related phenotypes in experimentally characterised proteins. Seven of the ten binding representatives exhibited *R≥* 77, and the median full-length rarity was 113.9. Binding had the second-highest median per-residue rarity (*R/L* = 0.369), exceeding activity, stability and expression (Fig. 1d–f; Supplementary Tables S3 and S9). Normalisation to the 80-residue randomised region gives

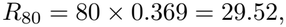

corresponding to an estimated fraction of approximately 10^−30^, nearly 19 orders of magnitude below the ATP-selection estimate. Even the median stability constraint (*R/L* = 0.311) gives *R*_80_ = 24.88, corresponding to a fraction approximately 14 orders of magnitude below the ATP-selection estimate. These are reference-specific model projections, not measurements of the same phenotype in the same random library; their significance lies in the magnitude of the constraints revealed when molecular requirements are specified in biologically characterised systems. The binding category includes functional proxies, such as the intrinsically disordered GCN4 activation domain^32^, rather than exclusively direct affinity measurements of folded proteins.

The biological basis of these constraints is evident in individual binding landscapes. In the SARS-CoV-2 receptor-binding domain, Starr et al.^14^ distinguished substitutions affecting ACE2 affinity from those affecting expression of folded protein. The retention of a fold does not by itself satisfy the requirements of receptor recognition. In the PDZ3 domain of PSD95, McLaughlin et al.^33^ demonstrated that binding specificity depends upon residues distributed throughout the structure, including positions distant from the ligand-binding interface. Molecular recognition thus imposes constraints extending beyond the chemical properties of residues in direct contact with the ligand: the surrounding protein architecture contributes to the specification of the interaction.

This distinction precedes the question of biological utility. A structurally organised interaction need not confer a fitness advantage or participate in an existing cellular process to impose substantial sequence constraints. Indeed, our binding estimates demonstrate extreme modelled sparsity without requiring the additional achievement of catalytic turnover or organismal fitness. The broader inference that functional proteins occur at a frequency of approximately 10^−11^ is therefore not established by the ATP-selection experiment. Its selection criterion did not independently establish the structural requirements presupposed by that generalisation. By resolving mutational constraints across diverse, biologically characterised molecular phenotypes, the present atlas provides a substantially more informative basis for assessing the sequence requirements of biological proteins than the recovery frequency of a single selected interaction. The apparent alleviation of the protein rarity problem rests upon extending a comparatively narrow operational criterion to a much broader category of molecular functionality.

### Functional specificity, structural stability and expression

Stability assays were the exception at full length, with a median *R* of 17.3 compared with 103.9 for activity assays, but the two categories had the same median per-residue rarity (0.311; Fig. 1f). This difference in full-length rarity reflects, in substantial part, the shorter constructs used in the stability experiments: 64 of the 66 stability representatives derive from the folding thermodynamics study of Tsuboyama et al.^15^, whose constructs span 37–72 residues (Supplementary Table S9).

This makes the stability estimates particularly informative. An activity or binding assay scores one function out of many that a variant could have, so a variant that fails it may still be functional on another substrate or partner. Descendants of a reconstructed ancestral yeast glucosidase specialised on different sugars, and one lineage improved an activity that was initially weak^34^. For proteins whose activities depend on a defined three-dimensional structure, loss of that structure compromises the common molecular basis of those activities, rather than simply changing substrate preference. The comparable per-residue rarity of stability and activity assays is therefore particularly striking, since the former measures a structural prerequisite shared by numerous potential biochemical activities.

Length normalisation also reveals the magnitude of the threshold-dependent constraints on folding: stability exhibited the highest median threshold sensitivity (Δ*R/L* = 0.684; Supplementary Table S5), despite its comparatively small absolute changes. The small absolute estimates in the stability category therefore do not indicate that structural competence imposes weak sequence constraints. The constraint per residue is comparable to that of biochemical activity, and its sensitivity to the functional threshold is at least as pronounced in this atlas.

A similar distinction applies to expression assays, which yielded a median full-length rarity of *R* = 58.7 and a median per-residue rarity of 0.344. Like stability, protein abundance is a comparatively function-agnostic phenotype: it does not require a protein to catalyse a particular reaction or bind a particular molecular partner. Nevertheless, the sequence constraints associated with maintaining protein abundance were comparable in magnitude per residue to those associated with maintaining specific biochemical activities. Using VAMP-seq to quantify intracellular protein abundance across 7,801 single-amino-acid variants of PTEN and TPMT, Matreyek et al.^13^ identified 1,915 variants associated with reduced protein abundance. These substitutions did not necessarily abolish the information required to encode a full-length protein but compromised its accumulation within the cellular environment.

The functional consequences of these constraints were particularly apparent in the paired measurements of enzymatic activity and intracellular abundance undertaken by Amorosi et al.^20^ for CYP2C9. Among 4,421 variants for which both measurements were available, approximately 56% of the variation in enzymatic activity was explained by protein abundance. Variants with abundance scores below approximately half that of the reference protein exhibited a median activity score of only 0.098. A substantial component of the mutational effects ordinarily attributed to enzymatic functionality therefore arises upstream of catalysis itself, from the requirement to maintain the intracellular availability of the enzyme.

The paired rarity estimates obtained here for CYP2C9 were remarkably similar, but 18.5% of the 4,421 matched substitutions exhibited discordant functional classifications (Supplementary Table S10).

This matters because different functional requirements need not act as strictly nested filters upon sequence space. Although intracellular abundance contributes substantially to enzymatic activity, the retention of sufficient abundance does not establish catalytic competence, while variants with reduced abundance may retain sufficient activity to satisfy the experimental activity criterion. Two phenotypes can therefore impose constraints of comparable aggregate magnitude while restricting different dimensions of sequence space.

This separation of molecular requirements extends beyond CYP2C9. Glucokinase activity and abundance assays separate effects on enzyme function from effects on protein levels^35;36^. KCNE1 measurements distinguish effects on channel function from effects on cell-surface expression^37^. Paired PTEN assays similarly distinguish activity and abundance phenotypes^38^. These examples motivate comparing the same substitutions across readouts, especially when activity depends on expression, folding or trafficking. The corresponding within-protein atlas comparisons are reported in Supplementary Table S10.

The presence of a valid open reading frame does not guarantee the production of an expressed protein. Between the genomic sequence and the mature protein lie several regulatory and molecular processes, including transcription, RNA processing, alternative splicing, translation and protein turnover. In eukaryotes, nucleotide substitutions within coding regions can disrupt splicing regulatory elements, alter the composition of transcript isoforms or introduce aberrant transcripts subject to degradation. In a massively parallel analysis of 4,964 disease-associated exonic mutations, Soemedi et al.^39^ found that approximately 10% disrupted splicing, illustrating how substitutions conventionally interpreted in terms of their encoded amino-acid changes can interfere with the production of the transcript itself. Protein abundance therefore represents one manifestation of a broader set of constraints operating between the genomic sequence and the mature protein, many of which are not captured by amino-acid-level mutational scanning.

The comparable per-residue rarity observed across stability, expression and activity assays is particularly consequential for the evolutionary interpretation of the atlas. Although the acquisition of alternative biochemical activities provides an important avenue for protein diversification^34^, the production of an adequately expressed and structurally competent protein remains a requirement across a broad range of such activities. Stability and expression thus extend the problem of functional sparsity beyond particular biochemical activities to the prerequisites of protein functionality itself.

### Length scaling and the accumulation of functional constraints

The central determinant of the scale of functional sparsity is the manner in which positional constraints accumulate with length. The assayed-region analysis directly examines this relationship without extrapolating to unassayed canonical regions. An increase in sequence length expands the total sequence space exponentially, and whether the estimated functional fraction declines correspondingly depends upon whether additional positions are accompanied by a compensating increase in positional tolerance. Two limiting cases can be distinguished. Under constant functional density, longer proteins would accommodate proportionally larger functional sets and the estimated fraction would remain approximately invariant with length. Under proportional accumulation of rarity, each additional residue contributes a further multiplicative constraint and the estimated fraction declines exponentially with length.

Restricting the analysis to experimentally assayed regions with documented natural-reference provenance (124 positive-rarity observations), estimated rarity followed *R*(*L*) = *aL*^*β*_*L*_^ with a pooled exponent of 1.014 (95% protein-bootstrap CI, 0.917–1.108; Fig. 6g; Supplementary Fig. S14 and Supplementary Table S16). The data were inconsistent with constant estimated density (*P* = 5.70 *×* 10^−42^), but did not distinguish the scaling exponent from unity (*P* = 0.772). All five phenotype-specific intervals excluded zero and encompassed unity. The proportional model achieved the lowest corrected Akaike information criterion among six candidate functions in the pooled analysis and marginally improved study-held-out prediction relative to the unrestricted power law. Importantly, the relationship was recovered from experimentally assayed regions, independently of extrapolation to the full canonical sequence.

The consequences of this relationship are substantial even across modest length intervals. In the stability cohort, the fitted power law predicts a decline in estimated density of approximately 12,700-fold between 52 and 66 residues (Fig. 6f).

The requirement imposed by constant density can be stated in terms of the effective amino-acid alphabet. For estimated functional density to remain invariant as proteins lengthen, mean positional rarity would have to decline inversely with length, which corresponds to a progressively greater geometric mean positional tolerance in longer sequences. In the structural stability cohort, the fitted effective alphabet at 66 residues was approximately 10.2 amino acids per position, compared with the 11.2 states required to maintain the estimated density observed at the cohort median length of 57 residues. Compensatory increases in positional tolerance of the magnitude required were not observed within the fitted cohort (Supplementary Fig. S15 and Supplementary Table S16).

The multisubstitution analysis provides complementary evidence about whether additional substitutions tend to relieve or exacerbate the constraints represented by the factorised estimator. Across 67 assays, there was little net directional bias with equal protein weighting (predicted minus observed retention, −1.20 percentage points; 95% CI, −4.66 to 2.40), whereas record weighting produced a 9.84-percentage-point overprediction (Fig. 5a; Supplementary Fig. S2 and Supplementary Table S13). The aggregate agreement under equal protein weighting supports the use of positional tolerances as a first approximation across these sampled proteins; the record-weighted discrepancy reveals substantial restriction in heavily sampled landscapes.

At greater mutational distances, however, restrictive departures could become pronounced. In avGFP, the predicted retention at ten substitutions exceeded the observed retention by 128-fold; CreiLOV exhibited a similar, though smaller, discrepancy at fourteen substitutions (Fig. 5b; Supplementary Fig. S5 and Supplementary Tables S13–S14;^7;25^). Across all eligible consecutive-depth comparisons, the marginal change in additional rarity, Δ*R*(*k*) − Δ*R*(*k−* 1), where Δ*R*(*k*) = log_10_[*P*_pred_(*k*)*/P*_obs_(*k*)], exhibited positive directional bias at every displayed transition. This predominance persisted in fixed assay cohorts, controlling for changing membership; in the four-assay cohort spanning depths three to ten, median additional rarity increased from 0.008 to 0.219 log_10_ units (Fig. 5c,d; Supplementary Fig. S11 and Supplementary Table S20). Nonlinear accumulation of mutational effects offers one explanation^7;40^. The positive marginal bias at every displayed transition is particularly consequential: compensatory departures did not predominate at any of these comparisons, even though such departures occurred in individual landscapes. The directional evidence favours accumulating restriction rather than systematic relief of positional constraints across the sampled depths.

The two analyses address complementary aspects of the same problem. Multisubstitution measurements reveal a predominance of marginal restrictive departures at successive sampled depths, while the assayed-region analysis establishes approximately proportional scaling of estimated rarity across all five phenotypes. We retain the simpler proportional scaling regime without imposing an additional epistatic penalty. Extreme functional sparsity emerges even under this assumption: proportional accumulation of log rarity produces an exponential decline in functional sequence density, allowing the modelled functional set to grow in absolute size while occupying a progressively smaller fraction of the surrounding sequence space.

### Molecular reuse and residual specification in giant proteins

Molecular reuse provides an important test of the persistence of sequence sparsity at the scale of giant proteins. Protein sequences are frequently constructed from recurrent molecular components, and repeated domains, tandem duplications and higher-order superstructures might substantially reduce the effective sequence specification of a large protein relative to its canonical length. If giant proteins were essentially concatenations of a small number of distinct parts, their apparent length would overstate the sequence information they require.

The comparative RefSeq survey establishes that this issue is not confined to a few animal proteins^28^. Giant proteins were identified across all eight sampling strata, including bacteria and archaea, yielding 216,262 exact-unique giants (Fig. 7a; Supplementary Table S17). We therefore developed an assembly-inspired decomposition^26;27^ to distinguish exact constructive complexity from the effective sequence length remaining after detectable molecular reuse.

The lossless Re-Pair grammar gives an independent measure of exact sequence construction. Although natural sequences generally required fewer operations than composition-preserving shuffles, the median reduction relative to the shuffle cost was only 1.08% (Fig. 7b,c; Supplementary Figs. S16–S17 and Supplementary Table S17). For human Titin, the recovered grammar gives a constructive upper bound of 14,812 operations and the distinct-substring argument establishes a lower bound of 7,285:

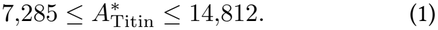

The verified 33-residue fragment reused twice illustrates how hierarchical reuse operates (Fig. 7g; Supplementary Figs. S18– S19;^29^). These formal bounds independently establish that extensive molecular repetition can coexist with substantial exact constructive complexity.

Exact identity captures only one form of reuse. The expanded sequence-only analysis allows divergent copies to receive credit through multiscale local alignment without an explicit minimum identity threshold. Candidate scores are evaluated against maxima from five whole-protein randomisation schemes, including local composition, directed dipeptide and recurrent short-motif preservation. The most permissive policy accepts a maximum empirical tail probability of 0.20, and discounts entire qualifying intervals, including mismatches and unpaired residues, under nonoverlapping representative-to-copy assignment. This deliberately generous full-interval credit extends to divergent copies rather than restricting reuse to identical residues. The independent fifth-null benchmark of 220 sequences reduced spurious credit in short-motif negative controls from 24.93% to 3.23% without an observed loss of assigned-pair recovery across the five positive test conditions. The calibration was selected on these controls, rather than on the resulting natural-protein lengths (Supplementary Figs. S20–S22 and Supplementary Table S21).

Titin’s domain architecture illustrates how recurring domain order can coexist with sequence divergence. Its canonical sequence contains 318 nonoverlapping annotated modules, of which 317 are sequence-distinct, arranged with recurrent seven- and eleven-domain motifs each repeated five consecutive times^9^. Despite this conservation of domain ordering, corresponding positions within successive superrepeats shared a mean aligned sequence identity of only 50.63% with those of the first copy. Coverage-weighted identity was 0.571 for corresponding domain positions across pairs of distinct superrepeat copies, compared with 0.366 for alternative positions within the same domain families, a difference supported by a blocked permutation test (*P* = 1*/*2,001) and robust to exclusion of individual copies (Fig. 8c; Supplementary Figs. S25–S26 and Supplementary Table S19). Hierarchical repetition in Titin therefore preserves architecture and phase-specific similarity without reproducing amino-acid sequence. These comparisons quantify phase-specific similarity and exact sequence divergence independently of the rarity model.

Under the selected five-null policy, the 115 detailed cases retained a median of 81.96% of their canonical residues (range 24.05–100%; Fig. 7d–f; Supplementary Table S17). Human Titin retained 26,569 of 34,350 residues (77.35%), whereas butterfly fibroin retained only 1,767 of 4,892 (36.1%). This contrast demonstrates why a single universal discount for molecular reuse would be inappropriate. Applying the stability calibration to the retained catalogues gave conditional power-law exponents of 520.80–8,458.94 across the ten representatives. For Titin the power-law estimate was 7,876.86 (95% calibration interval, 248.96–48,894.60), and the independently fitted proportional estimate was 7,773.01 (Fig. 8d– g; Supplementary Fig. S30 and Supplementary Table S18). The central predictions of the two models agree to within approximately 1.4% across all ten examples, although their uncertainty differs substantially. Reuse reduces Titin’s power-law exponent by 2,312.47 units, compared with a reduction of 924.23 in fibroin (Fig. 8e).

Modular architecture provides a mechanistic rationale for extrapolating the stability calibration to giant proteins. Titin comprises numerous components whose relevant structural properties must be maintained, rather than a single cooperatively folding unit. If the retained components each require structural competence, and their constraints combine approximately independently, the logarithms of their retained fractions add. The proportional model is a natural representation of this accumulation; the stability data are consistent with it, and it performed best among the evaluated models in study-held-out prediction within that cohort.

A particularly informative sensitivity analysis grants still more extensive reuse by exploiting independent domain annotations and sequence or topology support. Under this architecture-aware representation, the retained Titin catalogue falls to 7,615 residues, rather than 26,569. Held-out profile searches recovered 44 of 44 fibronectin type III modules and 48 of 49 immunoglobulin-like modules (Supplementary Fig. S29 and Supplementary Table S21). These observations substantiate substantial homologous reuse beyond the principal sequence-only catalogue. Nevertheless, the proportional projection for this reduced catalogue is still approximately 2,228 log_10_ units. The architecture-aware scenario is separate from the principal estimate and grants full-domain credit even though divergent copies still require edit and ordering information for exact reconstruction.

The giant-protein analysis thus quantifies modelled residual sparsity under a combination of comparatively accommodating assumptions: approximately proportional accumulation of structural constraints, no additional restrictive epistatic penalty and extensive credit for molecular reuse. The stability calibration addresses structural competence rather than retention of a particular catalytic activity, and the architecture-aware analysis extends reuse credit well beyond the principal sequence-only catalogue. Large residual rarity exponents persist across both fitted scaling relationships and these substantially different catalogue representations. Molecular reuse and extreme sparsity are therefore compatible within the empirically calibrated model. Even the extensive domain-level credits leave a catalogue thousands of residues long; proportional accumulation of the measured stability constraints is sufficient to generate enormous residual rarity.

### Fitness constraints and evolutionary bootstrapping

The fitness assays yielded the highest median full-length rarity in the atlas (*R* = 141.8), with 43 of 59 proteins exhibiting *R ≥* 77 (Fig. 1d,e; Supplementary Table S3). These assays warrant separate consideration because their experimental readout is not necessarily the retention of a particular biochemical activity but the consequences of sequence variation for fitness under a defined set of cellular and environmental conditions.

The acquisition of a novel biochemical activity is distinct from the acquisition of a fitness advantage. For a newly acquired activity to contribute to adaptive evolution, it must be relevant to the cellular and environmental context in which it arises. A substitution that abolishes an existing activity while introducing another may produce a structurally stable and biochemically active protein but nevertheless reduce organismal fitness. This dependence on environmental context has been demonstrated by comprehensive mutational scanning of the molecular chaperone Hsp90, in which substitutions conferring growth advantages under particular environmental conditions incurred fitness costs under others^41^.

The molecular basis of this contextual dependence was particularly apparent in the Hsp90 fitness landscapes characterised by Flynn et al.^41^. Under standard growth conditions, the most mutation-sensitive residues were predominantly associated with ATP binding and ATP-dependent conformational changes. Under environmental stress, however, the contribution of interactions with client proteins and co-chaperones became considerably more pronounced. Approximately 65% of environmentally responsive residues were associated with molecular interactions, compared with approximately 15% of other residues. Moreover, 663 substitutions exhibiting wild-type-like fitness under standard conditions produced temperature-sensitive phenotypes. The sequence constraints associated with fitness therefore emerge not exclusively from the intrinsic biochemical properties of a protein but also from its interactions with the molecular machinery within which it operates.

The importance of cellular background is also illustrated by Giacomelli et al.^42^, who measured the consequences of TP53 variants under pharmacological selection in cells with or without endogenous wild-type p53. The wild-type background permits detection of dominant-negative effects that a p53-null background cannot reveal in the same way. The assays also apply different selection criteria, so their differences reflect both cellular context and assay design. The paired atlas comparisons are reported in Supplementary Table S10.

Fitness assays address this distinction more directly than activity assays. A variant need not retain the precise biochemical activity of the reference protein to pass a fitness assay, provided that its overall consequences satisfy the experimental fitness criterion. Even under this broader definition of functionality, fitness assays exhibited the highest median per-residue rarity (*R/L* = 0.381) of the five phenotype categories.

This distinction is particularly relevant to evolutionary bootstrapping, by which successive functional innovations build upon an existing repertoire of biological functions. Unlike the de novo acquisition of a biochemical activity in isolation, the diversification of an existing biological system takes place under constraints imposed by its established molecular machinery. Novel activities arise in organisms whose survival and reproduction already depend upon numerous functional interactions. The fitness landscape encountered by a protein is therefore partly a consequence of the functional innovations that preceded it.

The accumulation of functional innovations has two opposing implications for subsequent protein evolution. An increasingly diverse repertoire provides additional starting sequences from which novel activities can emerge, while the integration of proteins into established biological systems introduces constraints associated with preserving existing functions and molecular interactions. The Hsp90 experiments provide a molecular illustration of the latter effect: the functional consequences of substitutions depend partly upon the interactions that the protein must sustain with its clients and co-chaperones. The expansion of an existing functional repertoire therefore need not produce a corresponding expansion of the mutational trajectories available to each of its constituent proteins.

Gene duplication is particularly consequential in this context because it partially decouples these two effects. By preserving an existing function in one copy while permitting the other to accumulate substitutions, duplication can relax the fitness constraints that would otherwise restrict exploration of alternative sequences^43^. The experimental evolution of distinct enzymatic activities through gene amplification and subsequent divergence has demonstrated the capacity of this mechanism to facilitate functional innovation under continuous selection^44^.

The magnitude of the rarity estimates obtained from fitness assays underscores the evolutionary significance of mechanisms that permit functional innovation without compromising existing biological functions. The sparsity observed in these assays concerns not merely the production of biochemically active proteins but their accommodation within functioning biological systems.

### Historical contingency and functional rarity

Historical contingency is often invoked to qualify the evolutionary significance of the rarity of individual protein functions. In the Gouldian sense, historical contingency refers to the dependence of evolutionary outcomes on the particular sequence of events preceding them. Replaying natural history need not produce the same organisms, molecular structures or biochemical activities^45;46^.

This presents an important objection to arguments based on the rarity of particular protein functions. Even if the fraction of sequences exhibiting *β*-lactamase activity were 10^−77^, evolution was not necessarily required to discover *β*-lactamase. Alternative evolutionary histories could have produced different enzymes, metabolic capabilities and ecological interactions.

The generality of extreme rarity in the present atlas changes the force of this objection. Whereas the emergence of a particular enzyme may be historically contingent, alternative biochemical innovations still encounter requirements for structural competence, expression and compatibility with their biological environment. The stability, expression and fitness landscapes reveal substantial constraints on these more general requirements (Fig. 1f). Invoking alternative historical outcomes therefore does not remove the pervasive sparsity of the molecular systems through which those outcomes must be realised.

A further distinction concerns historical necessity and historical accessibility. Consider an idealised evolutionary history in which a lineage successively acquires functional innovations indexed by

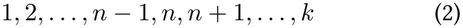

where the *n*-th innovation corresponds to the acquisition of *β*-lactamase activity. An argument based on the improbability of this complete historical sequence would implicitly treat the observed trajectory as a predetermined outcome. Gouldian contingency challenges this premise because numerous alternative evolutionary histories may have been possible.

A more restricted question concerns the accessibility of the transition from the preceding functional repertoire to the innovation that actually occurred. Let

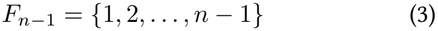

represent the functional repertoire preceding the acquisition of the *n*-th innovation. The relevant quantity is then a historically conditioned probability of the form

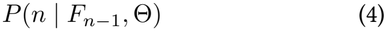

where Θ specifies the ancestral sequences, population dynamics, mutational processes, environmental conditions and time horizon governing the transition.

This formulation does not require *β*-lactamase to have been an inevitable or necessary evolutionary outcome. Rather, it treats its emergence as a transition between historically related biological states, the accessibility of which depends upon the functional repertoire and evolutionary conditions preceding it.

The importance of conditioning evolutionary accessibility upon historical initial conditions has been demonstrated experimentally. In the long-term evolution experiment with *Escherichia coli*, the acquisition of aerobic citrate utilisation depended upon preceding evolutionary changes that potentiated the subsequent innovation. Experimental replay from different points in the population’s history revealed differences in its capacity to acquire the novel phenotype^47^. Historical contingency in this instance was not merely an explanation for differences between evolutionary outcomes but a property of the accessibility of those outcomes from different ancestral states.

Gouldian contingency therefore changes the formulation of the evolutionary problem rather than eliminating it. The recurrence of extreme functional rarity across the present atlas extends the significance of this distinction beyond the historical emergence of *β*-lactamase to protein innovations more generally. The particular molecular innovations realised during natural history may have been contingent, but the sequence constraints associated with producing, maintaining and diversifying functional proteins are pervasive.

### Robustness regions and phenotypic equivalence classes

The existence of multiple molecular realisations of a biochemical function increases the number of sequences satisfying that function, but abundance and mutational connectivity are distinct properties. This distinction is fundamental to interpreting functional analogues in a sparse sequence space.

Maynard Smith^2^ recognised the importance of connectivity between functional sequences, introducing the concept of protein space and arguing that evolutionary accessibility depends upon mutational paths through functional intermediates. This framework has subsequently been developed through the study of genotype networks and the organisation of molecular phenotypes in sequence space^3;4^.

For a protein of fixed length *L*, the amino-acid sequence space can be represented as

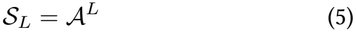

where *A* denotes the 20-letter amino-acid alphabet. The total number of possible sequences is therefore 20^*L*^. For a specified functional phenotype *ϕ*, we define its phenotypic equivalence class as the set of sequences satisfying a common functional criterion:

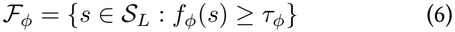

where *f*_*ϕ*_(*s*) denotes the functional score of sequence *s* and *τ*_*ϕ*_ denotes the threshold defining functionality.

Membership in a phenotypic equivalence class does not imply mutational connectivity. Two sequences may perform the same biochemical activity while differing at most amino-acid positions and lacking a continuous series of intermediate sequences that retain that activity. If sequence space is represented as a graph in which two sequences are adjacent when they differ by a single amino-acid substitution, the subgraph induced by a phenotypic equivalence class may comprise multiple connected components:

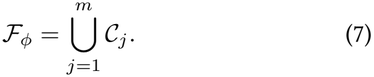

We refer to the connected component of phenotype-retaining sequences containing a particular reference sequence as its robustness region. Within such a region, sequences can be connected through successive substitutions without falling below the specified functional threshold.

The present position-factorised model provides a framework for interpreting the magnitude of the constraints associated with such regions. In the idealised case where the functional amino-acid states at every position are known and act independently, the model defines a Cartesian product of accepted residue states. This product constitutes a connected region under single-substitution adjacency, since any two sequences within it can be connected by successively exchanging accepted residue states.

An important implication of the atlas is that substantial mutational robustness can coexist with extreme sequence rarity. A median per-residue rarity of approximately 0.3 corresponds to a geometric mean of approximately ten accepted amino-acid states per position. Under the position-factorised model, a protein of 300 residues with this degree of tolerance would have approximately 10^300^ phenotype-retaining sequences within a total sequence space of approximately 10^390^ possibilities. Its functional fraction would nevertheless be approximately 10^−90^. Thus, even an extraordinarily large repertoire of mutually accessible functional sequences can constitute a vanishingly small fraction of the total sequence space. This illustration corresponds to the fitted regime in which modelled functional sets grow in absolute terms while contracting as a fraction of the surrounding space.

The positional profiles obtained here further illuminate the organisation of these modelled regions. In GFP and ubiquitin, 54.0% and 50.4% of the summed positional rarity, respectively, are attributable to the most constrained tenth of measured residues, whereas the corresponding proportion in TEM-1 is 29.7% (Fig. 4d; Supplementary Tables S7 and S11). The Gini coefficients of positional contributions were 0.512 for TEM-1, 0.666 for GFP and 0.726 for ubiquitin. These differences suggest that robustness regions are better conceptualised as anisotropic structures than as isotropic neighbourhoods surrounding a reference sequence. Highly constrained residues restrict particular dimensions of sequence space, while permissive residues provide dimensions along which variation can accumulate. Proteins with comparable rarity estimates may consequently differ considerably in the directions available for mutational exploration.

The molecular identities of the residues contributing to these positional constraints are particularly informative. Among the highly constrained residues identified in GFP were Tyr66 and Gly67, which participate directly in chromophore formation, and Arg96, which contributes to chromophore maturation. These observations are consistent with the structural distribution of mutational effects described by Sarkisyan et al.^7^, in which substitutions exerting the greatest effects on fluorescence preferentially affected inward-facing residues associated with the chromophore. The concentration of sequence constraints within a relatively small subset of residues therefore has a molecular counterpart in the spatial organisation of the protein itself (Supplementary Table S11).

A comparable relationship is apparent in ubiquitin. The highly constrained residues identified in the E1 activation assay of Roscoe and Bolon^24^ included Gly75 and Gly76 at the C-terminus, Arg72, which contributes to recognition by the ubiquitin-activating machinery, and Ile44 and Val70, which form part of the canonical hydrophobic interaction surface of ubiquitin. The positional rarity profile therefore reflects the molecular requirements of the particular phenotype being interrogated, rather than an undifferentiated intolerance to sequence variation throughout the protein. That the TEM-1 catalytic nucleophile ranked only 88th among positional contributions, with 18 other positions admitting no tested alternative, indicates that these profiles are not reducible to annotated active-site residues.

The atlas therefore resolves two complementary properties of sequence-space sparsity: its magnitude and its directional heterogeneity. Comparable total rarity can conceal markedly different distributions of constrained and permissive positions, with correspondingly different opportunities for local sequence diversification.

The paired phenotype measurements examined here suggest a further geometrical consideration. Different molecular requirements can restrict different dimensions of sequence space even when their aggregate rarity estimates are comparable. The discordant CYP2C9 classifications discussed above illustrate this distinction (Supplementary Table S10). More generally, if two phenotypes are represented by the equivalence classes 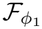and 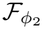, the set of sequences satisfying both requirements is given by

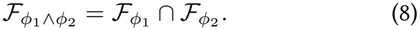

The magnitude of this intersection cannot be inferred from the sizes of the two classes alone. Consequently, neither comparable rarity estimates nor the retention of one molecular phenotype establishes the extent to which another phenotype remains accessible within the same mutational neighbourhood.

Epistasis can fragment the Cartesian-product region or reconnect parts of it through compensatory combinations. The multisubstitution results discussed above, together with the discordant double-mutant and quantitative-score analyses (Supplementary Figs. S1, S3–S6 and Supplementary Tables S13–S14), illustrate both possibilities. Combinatorial measurements therefore complement the positional profiles by resolving how accepted residue states interact to shape robustness regions.

Evolutionary trajectories may also connect distinct robustness regions through intermediates performing alternative functions or through changes in selective conditions^3^. The accessibility of a robustness region is therefore not restricted to trajectories that retain its defining phenotype throughout their history.

Consider the existence of several evolutionarily unrelated proteins capable of hydrolysing *β*-lactam antibiotics. Although their collective existence increases the prevalence of *β*-lactamase activity in sequence space, their respective robustness regions may be separated by considerable mutational distances. The evolutionary discovery of one realisation of *β*-lactamase activity would therefore not necessarily facilitate the discovery of another. Ferrada and Wagner^4^ demonstrated that different neighbourhoods of protein sequence space contain different repertoires of biochemical functions, such that the functional innovations available to a protein depend upon its location in sequence space.

The distinction between robustness regions and phenotypic equivalence classes is particularly consequential given the magnitude of the rarity estimates obtained here. The existence of alternative enzymes, or indeed alternative biochemical activities that could have fulfilled comparable biological roles, does not in itself explain the emergence of the protein families observed in natural history. An extensive repertoire of phenotype-retaining sequences may facilitate diversification once a robustness region has been reached without necessarily facilitating its initial discovery. The existence of large robustness regions is therefore no answer to their extreme sparsity relative to the surrounding space. Mutational robustness accounts for opportunities for diversification within a functional region; it does not in itself account for initial access to that region.

### Ancestral initial conditions and sequence-space saturation

The principal advantage of evolutionary exploration over uniform sequence sampling derives from its initial conditions. Evolution does not ordinarily sample amino-acid sequences uniformly from the entirety of sequence space but proceeds through the modification of existing sequences. If historically available proteins occupy neighbourhoods from which novel robustness regions are accessible, the extreme rarity of those regions relative to the total sequence space may bear little resemblance to their accessibility from those particular starting points. Conversely, even a comparatively large functional region may be difficult to reach if it is separated from available ancestral sequences by intermediates that cannot be retained under prevailing selective conditions.

The importance of favourable initial conditions in protein evolution can be traced to Maynard Smith^2^, in whose formulation of protein space evolutionary diversification proceeds through successive substitutions connecting functional sequences rather than through independent sampling of the entire sequence space. The subsequent development of genotype-network theory demonstrated how the accumulation of substitutions that preserve an existing phenotype can bring a protein into mutational proximity with sequences exhibiting alternative phenotypes^3;4^. Evolutionary bootstrapping extends this principle across successive functional innovations. The acquisition of the *n*-th innovation modifies the functional repertoire from *F*_*n −* 1_ to *F*_*n*_, thereby altering the initial conditions governing subsequent innovations. Each newly acquired protein introduces a potential starting point for further diversification, permitting exploration of sequence space through a succession of locally accessible transitions rather than through direct exploration from a single ancestral sequence.

The accessibility of novel functional regions from an existing protein repertoire depends not only upon the sequence identities of its constituent proteins but also upon the functional demands imposed upon them. This distinction was demonstrated experimentally in one of the *β*-lactamase studies underlying the present atlas. Stiffler et al.^12^ characterised the mutational landscape of TEM-1 under selection for resistance to ampicillin and cefotaxime. Substitutions facilitating the acquisition of cefotaxime resistance were frequently tolerated under weak selection for ampicillin resistance but became deleterious when selection for the existing function was intensified. Thus, the same ancestral sequence can provide substantially different opportunities for functional innovation depending upon the requirements imposed upon its existing activity.

The ampicillin-selection dataset forms part of the *β*-lactamase collection analysed here (Fig. 3; Supplementary Table S6). The magnitude of a robustness region is therefore not a fixed property of the sequence independently of the criterion imposed upon it. Mutational proximity to a novel functional region is insufficient to establish its evolutionary accessibility.

However, even the availability of a closely related ancestral sequence does not guarantee the existence of accessible mutational trajectories. This has been demonstrated experimentally in *β*-lactamase itself. Weinreich et al.^48^ examined the effects of five substitutions that collectively confer an approximately 100,000-fold increase in antibiotic resistance. Of the 120 possible mutational orders connecting the ancestral and derived alleles, 102 were inaccessible under a requirement for progressively increasing resistance. Thus, even when a relevant starting sequence and an advantageous endpoint are known, the number of mutational trajectories connecting them can be substantially restricted by epistasis.

A more fundamental consideration concerns the extent to which an ancestral sequence retains its search advantage as the mutational distance separating it from a novel functional region increases. A protein of fixed length *L* can be represented as a point in a *q*-ary Hamming space, where *q* = 20. The Hamming distance between two sequences is the number of positions at which their amino-acid identities differ. The number of sequences at exactly *d* substitutions from a reference sequence is

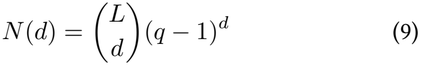

and the number within a Hamming ball of radius *d* is

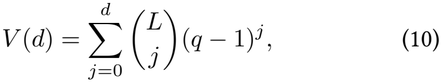

so that the fraction of the total sequence space contained within this ball is *V* (*d*)*/q*^*L*^.

Although the number of sequences contained within a given mutational radius increases rapidly with that radius, these neighbourhoods can still constitute minute fractions of the total sequence space. For a protein of 300 residues, the number of sequences within ten substitutions of a reference sequence is approximately 10^31^, yet these constitute only approximately 10^−359^ of the total sequence space. If novel robustness regions are preferentially concentrated within such neighbourhoods, an existing protein provides an enormous search advantage over uniform sampling.

However, for independently and uniformly sampled amino-acid sequences, the expected Hamming distance is

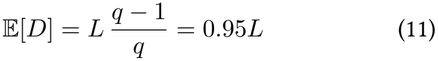

with variance

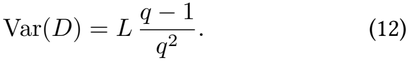

Thus, most independently sampled sequences differ at approximately 95% of their positions, with relative distances becoming increasingly concentrated around this expectation as sequence length increases. The mutational neighbourhoods within which ancestral sequences confer the greatest advantage therefore occupy exceptionally small fractions of a high-dimensional sequence space.

The progressive accumulation of substitutions can diminish the information provided by an ancestral sequence. Under a neutral, symmetric substitution process, if substitutions occur independently at each position with total rate *µ*, and each alternative amino acid is equally likely, the probability of observing the ancestral amino-acid identity at time *t* is

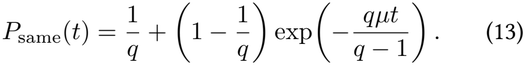

As *t* increases, this probability approaches 1*/q*, and the expected Hamming distance from the ancestral sequence approaches 0.95*L*. In this saturation regime, the distribution of descendant sequences approaches that of independently sampled sequences, progressively eroding the search advantage conferred by the ancestral initial condition. Although selection and structural conservation can preserve dependence upon ancestral states beyond that predicted by this neutral model, the analysis illustrates that ancestral sequence identity cannot be assumed to confer an indefinitely sustained search advantage.

Historical estimates of the number of cells that have occupied Earth and of protein sequence-space exploration^49;50^ place an important constraint on the available opportunities for molecular exploration. In a space as sparse as the present atlas indicates, the distribution of those opportunities relative to functional regions is decisive: the advantage of local exploration depends on whether viable trajectories connect the available starting sequences to new molecular phenotypes.

Evolutionary bootstrapping offers a potential means of circumventing saturation if successive functional innovations establish new starting points from which further robustness regions are locally accessible. Its explanatory power, however, depends upon the distribution of those regions relative to historically available protein repertoires. If the acquisition of novel protein families requires exploration approaching the saturation regime, without accessible intermediate functional regions, the advantage conferred by ancestral initial conditions may be substantially diminished.

With median full-length rarity exponents exceeding 100 in activity, binding and fitness assays, the present atlas makes the distinction between these regimes particularly consequential. An ancestral protein repertoire does not constitute favourable initial conditions merely by virtue of being functional or molecularly complex. Its capacity to circumvent the extreme combinatorial sparsity documented here depends upon its position in sequence space relative to the robustness regions subsequently acquired. The central problem is therefore whether the ancestral protein repertoires available throughout natural history were sufficiently favourably positioned, and whether successive functional innovations could sustain that advantage across the extraordinary radiation of protein diversity.

### Methodological limitations

The primary rarity calculation combines positional tolerances independently. In its idealised Cartesian-product interpretation, variants that carry only individually accepted residue states are counted as functional. Epistasis may invalidate that construction in either direction^8^. The multi-mutant analysis quantifies deviations from a position-based baseline at the tested depths. Because the baseline uses position-level tolerances rather than exact replacement identities, departures reflect library composition and substitution identity as well as epistasis. The depth-dependent analysis also draws on a small number of independent landscapes: three compensatory assays leave the eligible set between depths six and eight, and the fixed-cohort directional trend tests were not significant (paired sign-flip tests, *P* = 1.00; Supplementary Fig. S11 and Supplementary Table S20). These results establish a directional predominance in the sampled comparisons, not a universal trend in negative epistasis. The product model estimates phenotype-retaining fractions under the independence approximation; the true size and connectivity of robustness regions require combinatorial measurements. The reported intervals are conditional on the positional model and fitted prior, and do not capture systematic extrapolation error or unmodelled interactions. Omitting an additional restrictive epistatic penalty does not guarantee a lower bound on true rarity.

Where mutational scanning is restricted to a particular domain, full-length extrapolation assumes that the estimated density of sequence constraints within that domain is representative of the remaining sequence. This is consequential for references comprising heterogeneous domains or polyproteins. The two largest estimates arose from the HCV NS5A and Zika envelope scans^18;19^; the corresponding regional estimates were 45.53 and 198.14, compared with full-length estimates of 1,611.58 and 1,344.84 (Supplementary Tables S1–S2). Our assayed-region analysis avoids extrapolation outside the assayed interval but retains the positional model and within-region imputation assumptions.

The giant-protein projections extrapolate a stability calibration drawn mostly from a single study^15^, over assayed lengths of 37–174 residues. The effective catalogues are themselves conditional on the bounded discovery search, null models and coordinate-assignment rule. In the matched held-out benchmark of 840 positive sequences, expansion of discovery and optimisation of assignment increased planted-pair assignment from 420 to 698 cases under the four-null comparison, and residue-level recall from 62.23% to 83.75%. Precision increased from 62.58% to 72.44%, indicating remaining false-positive credits. The independently selected fifth null substantially reduced short-motif confounding (Supplementary Fig. S22 and Supplementary Table S21). In the independent 40,000-residue stress tests, the high-effort search discovered planted pairs in all ten sequences and accepted nine, yet assignment recovered none of the five planted pairs in repeat-rich natural backgrounds. Increasing total credit through alternative optimisation did not improve recovery in those backgrounds (Supplementary Figs. S20–S22 and Supplementary Table S21). The selected catalogue length and modelled residual rarity are conditional estimates, not formal lower bounds. Calibration transfer may be affected by interdomain interactions, heterogeneous stability requirements and disordered segments; the calibration intervals exclude biological extrapolation and reuse-detection uncertainty. Full-interval reuse credit does not measure independent evolutionary origins, and exact constructive bounds quantify binary concatenation operations rather than evolutionary events. Reference matching establishes sequence provenance without experimentally confirming predicted full-length proteins.

The phenotype categories also encompass differences in experimental design that are not fully captured by their broad classifications. Expression assays, for example, include measurements of intracellular abundance, membrane insertion and surface trafficking, while some binding assays employ functional proxies rather than direct measurements of intermolecular affinity. Even where the same protein and substitutions are interrogated in two assays, differences in cellular background, experimental construct, score definition and functional threshold can influence the resulting estimates. The paired phenotype comparisons therefore describe differences between experimentally defined functional requirements rather than universally calibrated differences in biochemical competence.

The atlas comprises experimentally characterised proteins selected for deep mutational scanning rather than a random sample of all naturally occurring proteins. Reference-specific binding and stability estimates therefore do not constitute a census of all possible architectures satisfying the corresponding phenotype. Moreover, the rarity estimates associated with different proteins cannot be directly combined to estimate the fraction of sequence space exhibiting any biological function. Such a calculation would require knowledge of the number, size and overlap of the corresponding functional regions, including those that have not been sampled experimentally.

Translating functional rarity into evolutionary waiting times requires an explicit model of sequence-space exploration. Previous attempts to estimate the extent of protein sequence space explored over the history of life have demonstrated the sensitivity of such calculations to assumptions concerning the number of organisms, mutation rates, genome sizes and the number of functionally distinguishable amino-acid states^50^. The number of mutational opportunities available over natural history, even if bounded, cannot be compared with the reciprocal of a functional fraction without specifying the process by which sequences are sampled.

### Future studies

Beyond the proteins examined here, the computational framework and accompanying datasets provide a foundation for systematic investigations of functional sequence constraints. The rarity estimator permits comparisons across independently characterised mutational landscapes, while the positional and multisubstitution analyses enable the distribution and accumulation of functional constraints to be investigated within individual proteins. The molecular reuse framework is independently applicable to arbitrary protein sequences, allowing exact constructive complexity and residual sequence specification to be examined across molecular architectures. Together, these resources establish a common quantitative framework through which functional sparsity, mutational robustness and hierarchical molecular organisation can be investigated across diverse biological systems.^17^

The observed depth-dependent restrictive departures establish a basis for investigating how the magnitude and distribution of interactions vary across proteins. Residue-specific predictions and systematically matched multisubstitution libraries would resolve the contributions of substitution identity and interaction effects to these departures. Quantitative folding energetics provide a particularly informative system in which to extend the analysis.

Stability scans of longer constructs, particularly multidomain proteins, offer a direct extension of the observed length-scaling relationship. Measurements spanning the intermediate regime between small domains and giant proteins would quantify how structural constraints accumulate across modular architectures and refine the residual rarity projections.

Scans that measure the same variants for stability and for activity on more than one substrate would further distinguish loss of fold from shifts in substrate preference. The paired phenotype comparisons examined here demonstrate the value of this approach: similar aggregate rarity estimates can conceal substantially different patterns of mutational tolerance, while different functional requirements can impose constraints of markedly different magnitudes upon the same protein. Systematic measurements of multiple phenotypes within a common experimental framework would allow their intersections, rather than merely their marginal rarity estimates, to be characterised.

Combinatorial mutagenesis could extend these analyses to the topology of robustness regions, quantifying their fragmentation by epistasis, connectivity through compensatory substitutions and relationship to alternative phenotypes. Systematic profiling of multiple biochemical activities within the same mutational neighbourhood would be particularly informative in determining how the local robustness of an existing protein contributes to the accessibility of novel functional regions. The positional heterogeneity observed in the present atlas provides a natural basis for designing such experiments, allowing combinations of substitutions at highly constrained and permissive residues to be investigated separately.

A complementary direction concerns the reconstruction of historically relevant initial conditions for protein evolution. The last universal common ancestor (LUCA) provides a particularly informative starting point because it represents an ancestral functional repertoire from which the subsequent radiation of cellular life proceeded. Despite substantial variation between individual reconstructions, consensus analyses identify an ancestral functional core encompassing protein synthesis, nucleotide and amino-acid metabolism and the utilisation of organic cofactors^51^. More recent phylogenetic reconciliation suggests that LUCA possessed a comparatively elaborate genome encoding approximately 2,600 proteins^52^.

Starting from an ancestral repertoire that was restricted relative to modern protein diversity, subsequent evolution generated a substantial radiation of protein families, structures and biochemical activities. The estimated functional fractions of many proteins in the present atlas are considerably smaller than the historical *β*-lactamase estimate. The diversification of proteins following LUCA therefore provides a historically grounded system in which to investigate whether an ancestral repertoire supplied sufficiently favourable initial conditions for the emergence of such sparsely distributed functional regions.

Mapping modern protein diversity relative to reconstructed ancestral protein families and sequences would allow the search advantage conferred by ancestral initial conditions to be investigated quantitatively. The distribution of mutational distances separating successive functional innovations, together with the availability of viable trajectories between them, could form the basis of a dynamic model of evolutionary bootstrapping in which newly acquired proteins become additional starting points for subsequent diversification. Such a framework would permit the contributions of gene duplication, functional redundancy and successive molecular innovations to be evaluated against the magnitude of the sequence constraints documented in the present atlas.

The principal finding of this study is that extreme functional sparsity is not an isolated property of a particular protein, molecular function or experimental system, but recurs across the protein families and experimental phenotypes examined here. Such sparsity emerges in our estimates without exceptionally restrictive individual residues, superlinear accumulation of functional constraints or the absence of molecular reuse. Rather, even moderate positional constraints, accumulating approximately in proportion to sequence length, give rise to extraordinary reductions in the estimated density of functional sequences. The persistence of substantial modelled rarity after extensive credit for molecular reuse further illustrates the magnitude of this phenomenon at the scale of giant proteins. These findings place functional sparsity at the centre of our understanding of protein sequence space and its evolutionary exploration. The emergence of molecular innovation must ultimately be understood in the context of this sparsity, the organisation of functional regions and their accessibility from historically available protein repertoires.

## Methods

Full algorithmic specifications, parameter settings, validation procedures and additional sensitivity analyses are provided in Supplementary Methods.

### Estimation of functional sequence rarity

#### Data acquisition and functional classification

Deep mutational scanning (DMS) datasets were obtained from ProteinGym^16^. Processed substitution data matched release v1.1 and metadata matched release v1.3. Of 217 assays comprising 2,465,767 raw records, 207 assays (2,301,718 raw records) met the coverage and functional-class eligibility criteria. The assayed region was defined from metadata coordinates, defaulting to the full reference when coordinates were invalid and extending to encompass accepted mutation positions. Positional coverage included accepted single- and multiple-substitution records; substitution coverage used unique nonreference single substitutions divided by 19 times the regional length. Assays were ranked by eligibility tier, regional positional and substitution coverage, raw record count and assay identifier. One representative per UniProt identifier was selected, yielding 179 proteins across activity (33), binding (10), stability (66), expression (11) and fitness (59). Exact eligibility and parsing rules are given in the Supplementary Methods.

Validated single substitutions were deduplicated by retaining the first valid record. Primary functionality was defined using ProteinGym’s binary DMS_score_bin annotations. Four alternative classifications (q10, q25, q50 and q75) designated scores strictly above the corresponding within-assay single-substitution quantile as functional. Representative selection remained fixed across thresholds.

#### Positional tolerance, rarity and uncertainty

At position *i*, let *n*_*i*_ be the number of measured nonreference substitutions and *s*_*i*_ the number retaining function. Functional tolerance was estimated directly at completely measured positions and using an empirical-Bayes beta-binomial estimator elsewhere:

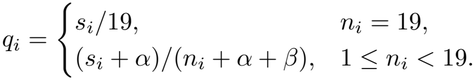

The beta prior parameters *α, β* were fitted independently for each assay and functional definition by marginal beta-binomial likelihood maximisation. Including the reference residue as a functional state and assuming a uniform 20-letter amino-acid alphabet gives *p*_*i*_ = (1 + 19*q*_*i*_)*/*20. We estimated functional sequence density using a position-factorised model:

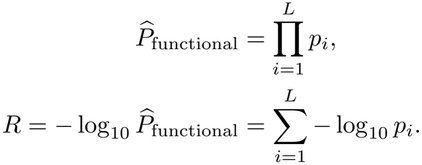

For unmeasured positions, positional rarity contributions were imputed from observed positions within the relevant regional or full-reference scope. Assay-level uncertainty was estimated using 200 stochastic replicates (seed 20261111), sampling complete-site functional counts from a binomial distribution and incomplete-site tolerances from the fitted beta posterior, then sampling missing positional contributions with replacement within each replicate. Reported estimates are replicate medians with 2.5th and 97.5th percentiles. These intervals are conditional on the positional model and fixed prior; they do not include unmodelled interactions or systematic extrapolation error. No additional epistatic penalty was imposed.

#### Threshold, phenotype and positional comparisons

Threshold sensitivity was assessed within proteins as *R*_*q*75_ − *R*_*q*10_, including normalisation by reference length. Five *β*-lactamase assays (four TEM-1 and one VIM-2) were examined individually. Rarity was projected to 150 residues using *R*_150_ = 150*R/L*, scaling uncertainty endpoints identically; inclusive empirical percentiles were calculated relative to the correspondingly scaled atlas. Associations with length were assessed for *R* and *R/L*. Positional profiles in TEM-1, GFP and ubiquitin used measured regional sites only; cumulative contributions were calculated after ranking positional rarity in decreasing order, and inequality was quantified by the Gini coefficient.

### Multisubstitution functional retention and length scaling

#### Multisubstitution predictions and directional bias

Eligible assays with at least 100 accepted multiple-mutant records were rescanned, yielding 1,612,330 binary-labelled multisubstitution records from 67 assays representing 66 protein identifiers. For variant *v* with substituted positions *M*_*v*_, predicted retention was 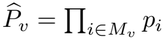. Missing positional tolerances were replaced by the assay mean, or 0.5 where unavailable. Observed and predicted retention were averaged over records within assays and substitution depths, and compared under record, assay and protein weighting. This position-based predictor does not condition on the identities of the exact alternative residues and is not a substitution-specific energetic epistasis null.

Additional rarity at depth *k* was defined as *g*_*a*_(*k*) = log_10_[*P*_pred,*a*_(*k*)*/P*_obs,*a*_(*k*)] for assay *a*. Cumulative departures were *g*_*a*_(*k*) and marginal departures were *g*_*a*_(*k*) *−g*_*a*_(*k −*1). Both were classified as restrictive (+1), compensatory (−1) or neutral (0) using a neutral band of *±*0.01 log units. Signed bias was (*N*_+_ − *N*_−_)*/N*_eligible_. Adjacent comparisons required at least 100 records at both depths. Analyses followed a nine-landscape candidate roster, restricting Gcn4 to its comparable low-depth series; fixed cohorts spanning depths 3–6 and 3–10 controlled for changing assay membership. Zero-retention observations were handled by one-sided binomial bounds, not pseudocounts. Depth contrasts used protein-level bootstrap intervals and paired sign-flip tests. Exact-double, continuous-score, trajectory-fitting and library-design sensitivity procedures are detailed in the Supplementary Methods.

#### Scaling with experimentally assayed length

The natural-reference cohort comprised 125 representatives (54 canonical and 71 naturally derived regions), selected after representative ranking. The primary fit used 124 positive regional rarity estimates, avoiding extrapolation from the assayed region to the canonical reference while retaining within-region imputation. Weighted least squares in natural-log space fitted *R*(*L*) = *aL*^*β*^ using inverse protein-row multiplicity weights, pooled and separately by phenotype. Confidence intervals and fitted curve bands were obtained from 2,500 protein-cluster bootstrap draws (seed 261125). Departure from proportional scaling (*β* = 1) was tested with protein-cluster-robust standard errors. Density was expressed as 10^*−R*(*L*)^ and paired length-quartile contrasts used the same parameter draws for both lengths. Alternative models, provenance, threshold and coverage sensitivities are described in the Supplementary Methods.

### Molecular reuse and giant protein sequence complexity

#### Comparative catalogue and exact assembly

Assembly-specific RefSeq protein FASTA files (release 238)^28^ were screened across 1,000 species in eight operational taxonomic strata. Eligible giants contained at least 2,000 canonical amino acids and were not designated partial or fragmentary. Predicted and isoform records remained eligible. Sequence hashes collapsed exact duplicates after screening. Record and species prevalence used screened records and successfully screened species, respectively. A purposively selected detailed cohort of 115 proteins and ten representative examples captured contrasting sequence architectures and constructive costs.

Exact construction was quantified using lossless Re-Pair binary grammars^29^, counting distinct reachable binary rules including final concatenations. This is a constructive upper bound, with *L −* 1 sequential joins as reference. If *D*_*k*_ denotes the number of distinct contiguous *k*-mers, a mathematical lower bound is max_*k∈{*2,3,4,5,8,16*}*_*⌈D*_*k*_*/*(*k−*1) *⌉*. Each grammar was verified by exact reconstruction. Natural costs were compared with exact-composition shuffled controls and other randomised sequences; the broad screen used three global shuffles and one uniform control per sequence. These measures concern formal sequence construction, not evolutionary events.

#### Sequence reuse detection and composition-aware calibration

Exact repeats were identified independently of the grammar using suffix arrays and longest-common-prefix traversal^53;54^. The principal exact backbone admitted disjoint spans of at least ten residues. Approximate candidates were discovered using contiguous and spaced reduced-alphabet seeds at four scales (48, 128, 320 and 768 residues), followed by affine local Smith–Waterman alignment with BLOSUM62^55–57^. The traced spans had to be disjoint, with at least ten paired columns and at least 65% bilateral coverage. No explicit identity floor was imposed. The search remains bounded and heuristic for approximate matches.

For an alignment with *I* identical residues among *n* paired columns, expected identity *p*_0_ =∑_*j*_ *f*_*j*_*g*_*j*_ was calculated from the two span compositions. The score was

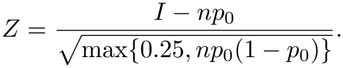

The full approximate search was repeated on five whole-protein nulls: global composition permutation, 64- and 256-residue block permutations, directed-dipeptide-preserving randomisation, and motif-preserving permutation. The last retains every coordinate covered by an exact six-mer occurring at least four times, shuffling other residues within 128-residue blocks. For each null, the maximum recovered score per replicate was used to calculate a plus-one empirical tail probability:

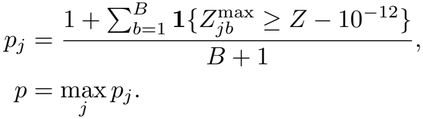

The ten representative cases used 99 replicates per null, the other 105 cases used 19. Strong, permissive and composition-aware approximate policies used *p≤* 0.05, 0.10 and 0.20 on the exact backbone, in addition to canonical and exact-only policies. The fifth null was selected on independent synthetic validation, not on natural-protein retained lengths. The broadest policy is exploratory, not a probability of evolutionary homology. Exact matches and whole-protein grammar nulls are distinct from approximate search calibration.

#### Effective sequence catalogue and validation

Nonoverlapping coordinate assignments maximised credited interval lengths under a direct representative-to-copy support rule. Each credited span required an accepted edge to an uncredited representative. Mixed-integer linear programming where feasible and deterministic assignment heuristics were compared; only certified solutions imply an optimum within the supplied graph. Entire credited intervals, including mismatches and unpaired residues, were discounted. If *U* is representative length, *T* retained literal length and *C* credited copy length, then

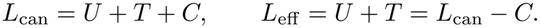

Ordering and edit instructions enabled exact decoding but were not included in effective length. Each policy was assigned independently. Retained length does not measure independent evolutionary origins.

An expanded held-out benchmark of 1,050 synthetic sequences across 35 conditions tested repeat discovery, acceptance, assignment, residue precision and recall, including negative controls. The original and expanded four-null searches were compared on their shared size range; a separate 220-sequence paired benchmark selected the fifth null. Independent giant-protein stress tests and alternative assignment methods assessed limitations. Orthogonal reviewed domain annotations, sequence/profile comparisons and a separate architecture-aware full-domain credit scenario assessed biological reuse not captured by the principal sequence-only search. Complementary sequence and profile searches used BLAST+^58^, MAFFT^59^ and HMMER^60^ (see Supplementary Methods).

#### Titin architecture and conditional residual structural rarity

Reviewed UniProt and sequence-matched RefSeq annotations were mapped independently of sequence-only reuse. Recurrent Titin domain-family patterns were detected in the nonoverlapping annotation partition. Corresponding phase positions across the eleven-domain super-repeat were compared with other same-family positions using global BLOSUM62 alignment and identity multiplied by minimum bilateral coverage. Significance was assessed by 2,000 family-block permutations, with copy-restricted permutations and leave-one-copy-out sensitivity.

The frozen stability calibration comprised 66 natural references or regions of 37–174 residues. The fitted power and proportional models were *f* (*L*) = 0.2900148852*L*^1.002160236^ and *f* (*L*) = 0.2925595242*L*, respectively. They were evaluated at canonical and effective lengths to obtain *R*_can_ and *R*_eff_, absolute reduction Δ*R* = *R*_can_ − *R*_eff_ and fractional reduction 1 − *R*_eff_ */R*_can_. The same 2,500 bootstrap parameter draws were used for both lengths. Intervals propagate calibration uncertainty conditional on model form and the fixed sequence catalogue. They exclude repeat-discovery and biological extrapolation uncertainty. These are conditional projections far outside the observed stability-length range, not measured giant-protein functional fractions.

### Statistical analysis and reproducibility

Protein-level summaries used one representative per UniProt identifier. Median intervals and Spearman correlation intervals used 10,000 bootstrap resamples; threshold-reaching proportions (*R ≥* 77) used Wilson intervals. Phenotype comparisons used Kruskal–Wallis and pairwise Mann–Whitney U tests, with epsilon-squared and Cliff’s delta. Threshold-reaching counts were compared using Pearson fixed-margin contingency tests and pairwise Fisher exact tests. Paired functional-threshold comparisons used Wilcoxon signed-rank tests. Holm correction was applied within relevant comparison families. Further test definitions, software and seeds are in the Supplementary Methods.

Analyses were implemented in Python and compiled sequence-analysis tools; figures were produced with Matplotlib. Processed data, accession and coordinate manifests, code and statistical outputs accompany the supplementary material and repository release. Code and data are provided through the accompanying research repository and Zenodo archive (see Data and Code availability).

#### Computational resources

The computational framework developed in this study is organised into reusable modules for functional rarity estimation, positional tolerance inference, multisubstitution analysis, empirical length scaling, exact constructive assembly, composition-aware molecular reuse detection and protein architecture analysis. These implementations permit the application of individual analytical procedures to independently supplied mutational landscapes, protein sequences and structural annotations.

The complete supplementary collection comprises 219 machine-readable datasets distributed across 11 supplementary data files, together with 21 supplementary table groups and 30 supplementary figure groups. The open-science distribution provides 216 datasets; three source-record worksheets and archived S16 target sequence values are withheld pending redistribution clearance. The resources include protein-level and residue-level rarity estimates, functional threshold comparisons, uncertainty distributions, multisubstitution landscapes, empirical scaling calibrations, comparative giant-protein catalogues, molecular reuse assignments and synthetic validation benchmarks.

The software distribution provides documented programming interfaces, command-line utilities, example datasets, analytical workflows and reproducible configurations for regenerating all eight principal figures from the released processed data. Full algorithmic specifications, parameter settings, data schemas and validation procedures are provided in the Supplementary Methods and accompanying software documentation. Full original-input reproduction remains incomplete for the archived raw ProteinGym audit input, the 1,000-species RefSeq survey and the original full benchmark orchestration.^17^

## Supporting information

Supplementary Data and Computational Resources: Complete Open-Science Distribution (216 Datasets)

Supplementary Methods: Computational and Statistical Framework

## Data availability

The experimental mutational scanning data analysed in this study were obtained from ProteinGym (https://proteingym.org/). Protein sequences and associated annotations were obtained from NCBI RefSeq and UniProt, using the releases and accession identifiers specified in the Methods and Supplementary Methods.

The Protein Sequence Rarity Atlas and accompanying computational resources are openly available through Zenodo^17^ (https://doi.org/10.5281/zenodo.24634371). The open-science distribution comprises 216 machine-readable datasets, including protein-level rarity estimates, positional constraint landscapes, multisubstitution analyses, empirical scaling calibrations, comparative giant-protein catalogues, molecular reuse assignments and synthetic validation benchmarks. The complete collection contains 219 datasets; three source-record worksheets and archived S16 target sequence values are withheld from the public distribution pending redistribution clearance. Source accession manifests, data dictionaries and acquisition procedures are provided through the accompanying <u>GitHub repository</u>. Original datasets and synthetic benchmarks are released under CC0 1.0, with third-party resources retaining their respective licensing terms.

## Code availability

The computational framework developed in this study is openly available at https://github.com/haziqmoinudeen-git/protein-sequence-rarity-atlas, with a versioned archival release deposited on Zenodo^17^ (https://doi.org/10.5281/zenodo.24634371). The software provides reusable Python implementations and associated compiled sequence-analysis tools for functional rarity estimation, multisubstitution analysis, empirical length scaling, exact constructive complexity, composition-aware molecular reuse detection and hierarchical protein architecture analysis. The distribution includes documented programming interfaces, command-line utilities, executable examples, validation tests, computational environment specifications and workflows for reproducing all eight principal figures from the released processed data. Original software is distributed under the MIT License; original documentation and scientific figures are distributed under CC BY 4.0. Third-party resources retain their respective licences and attribution requirements.

## Author contributions

H.M. conceived and designed the study, developed the computational methods and software, performed the analyses, interpreted the results, prepared the figures and drafted the manuscript. A.D. contributed to verification and revision of the manuscript. A.N. contributed to the literature review.

