## Supplementary Data and Computational Resources: Complete Open-Science Distribution (216 Datasets) for "Functional sparsity in protein sequence space across scales of molecular organisation": DATA_DICTIONARY_LICENSING.md

# Licensing scope for dictionary entries

The [data dictionary](DATA_DICTIONARY.tsv) preserves the scientific field definitions. Join its **File and sheet** names to the file and worksheet locations in the [licensing inventory](data_licensing.tsv). Original data are CC0 1.0. Source terms apply to incorporated measurements and annotations. Three individual assay extracts and the S16 source target sequence field remain indexed for [local reconstruction](RECOVERING_ASSAY_EXTRACTS.md).
