## Supplementary Data and Computational Resources: Complete Open-Science Distribution (216 Datasets) for "Functional sparsity in protein sequence space across scales of molecular organisation": References.md

# References

1. Notin, P. et al. ProteinGym: Large-scale benchmarks for protein fitness prediction and design. Adv. Neural Inf. Process. Syst. **36** (2023). https://arxiv.org/abs/2311.15691

2. Axe, D. D. Estimating the prevalence of protein sequences adopting functional enzyme folds. J. Mol. Biol. **341**, 1295–1315 (2004). https://doi.org/10.1016/j.jmb.2004.06.058

3. Sarkisyan, K. S. et al. Local fitness landscape of the green fluorescent protein. Nature **533**, 397–401 (2016). https://doi.org/10.1038/nature17995

4. O’Leary, N. A. et al. Reference sequence database at NCBI. Nucleic Acids Res. **44**, D733–D745 (2016). https://doi.org/10.1093/nar/gkv1189

5. Larsson, N. J. & Moffat, A. Off-line dictionary-based compression. Proc. IEEE **88**, 1722–1732 (2000). https://doi.org/10.1109/5.892708

6. Charikar, M. et al. The smallest grammar problem. IEEE Trans. Inf. Theory **51**, 2554–2576 (2005). https://doi.org/10.1109/TIT.2005.850116

7. Manber, U. & Myers, G. Suffix arrays: A new method for on-line string searches. SIAM J. Comput. **22**, 935–948 (1993). https://doi.org/10.1137/0222058

8. Kasai, T. et al. Linear-time longest-common-prefix computation in suffix arrays and its applications. In *Combinatorial Pattern Matching* (2001). https://doi.org/10.1007/3-540-48194-X_17

9. Smith, T. F. & Waterman, M. S. Identification of common molecular subsequences. J. Mol. Biol. **147**, 195–197 (1981). https://doi.org/10.1016/0022-2836(81)90087-5

10. Daily, J. Parasail: SIMD C library for global, semi-global, and local pairwise sequence alignments. BMC Bioinformatics **17**, 81 (2016). https://doi.org/10.1186/s12859-016-0930-z

11. Henikoff, S. & Henikoff, J. G. Amino acid substitution matrices from protein blocks. Proc. Natl Acad. Sci. USA **89**, 10915–10919 (1992). https://doi.org/10.1073/pnas.89.22.10915

12. Camacho, C. et al. BLAST+: architecture and applications. BMC Bioinformatics **10**, 421 (2009). https://doi.org/10.1186/1471-2105-10-421

13. Katoh, K. & Standley, D. M. MAFFT multiple sequence alignment software version 7: improvements in performance and usability. Mol. Biol. Evol. **30**, 772–780 (2013). https://doi.org/10.1093/molbev/mst010

14. Eddy, S. R. Accelerated profile HMM searches. PLoS Comput. Biol. **7**, e1002195 (2011). https://doi.org/10.1371/journal.pcbi.1002195

15. Tsuboyama, K. et al. Mega-scale experimental analysis of protein folding stability in biology and design. Nature **620**, 434–444 (2023). https://doi.org/10.1038/s41586-023-06328-6
