## Supplementary Data and Computational Resources: Complete Open-Science Distribution (216 Datasets) for "Functional sparsity in protein sequence space across scales of molecular organisation": Figure_07.pdf

### a RefSeq sampling and giant-protein prevalence

| Sampling stratum | Species | Giant records (%) | Species with giants (%) | Longest (aa) |
|---|---|---|---|---|
| Bacteria | 565 | 0.15% | 84.8% | 19,420 |
| Archaea | 155 | 0.05% | 54.8% | 9,692 |
| Plants & algae | 45 | 0.57% | 100.0% | 14,149 |
| Fungi | 65 | 0.71% | 100.0% | 12,227 |
| Protist stratum | 35 | 1.74% | 100.0% | 21,165 |
| Mammals | 30 | 3.45% | 100.0% | 35,499 |
| Other vertebrates | 55 | 4.29% | 100.0% | 37,630 |
| Invertebrates | 50 | 3.83% | 100.0% | 40,863 |

11,283,178 records · 245,649 giant records · 216,262 exact-unique giants

### b Absolute constructive assembly

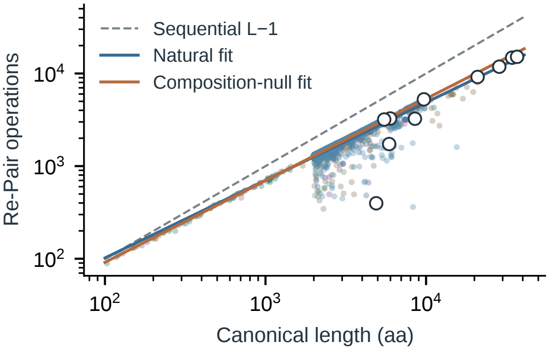


### c Gain beyond amino acid composition

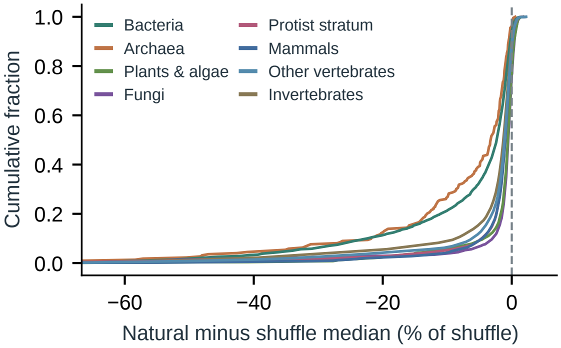


### d Sequence retained after reuse

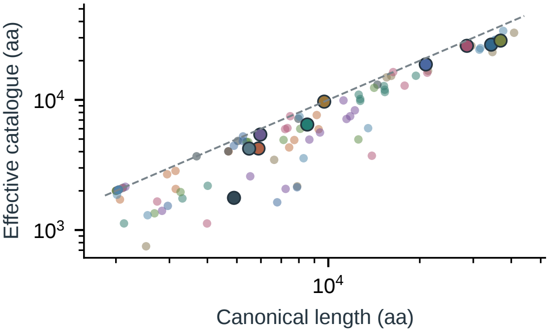


### e Sequence-only reuse criteria

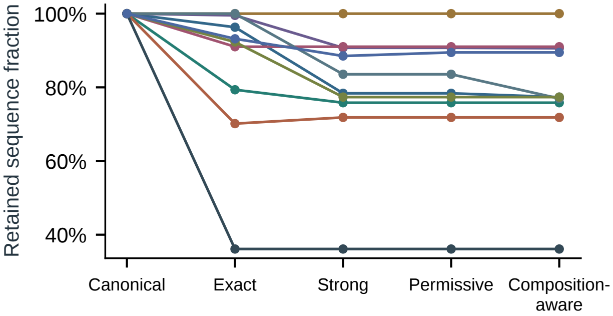


### f Representative giant proteins

| Protein | Length | Re-Pair | Effective |
|---|---|---|---|
| Human Titin | 34,350 | 14,812 | 26,569 |
| Human Nebulin | 8,525 | 3,248 | 6,464 |
| Human AHNAK | 5,890 | 1,730 | 4,231 |
| Red-algal Midasin | 5,973 | 3,266 | 5,412 |
| Archaeal LamG-like | 9,692 | 5,255 | 9,692 |
| Clam Titin-like | 28,580 | 11,835 | 26,014 |
| Grape Midasin | 5,487 | 3,183 | 4,223 |
| Turtle Titin | 36,880 | 15,128 | 28,528 |
| Butterfly fibroin | 4,892 | 397 | 1,767 |
| Mason bee Titin | 20,932 | 9,167 | 18,728 |

### g Exact hierarchical reuse in Titin

TTN exact fragment · 33 aa × 2 occurrences

VPEAPKEVVPEKKVPVPPPKKPEVPPTKVPEVP

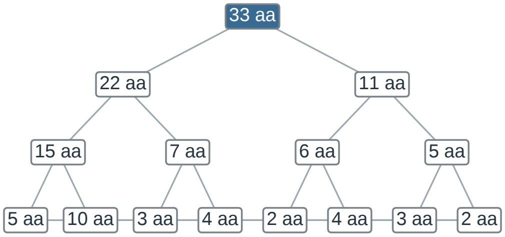


14,812 constructive operations · lower bound 7,285
