## Supplementary Data and Computational Resources: Complete Open-Science Distribution (216 Datasets) for "Functional sparsity in protein sequence space across scales of molecular organisation": Figure_08.pdf

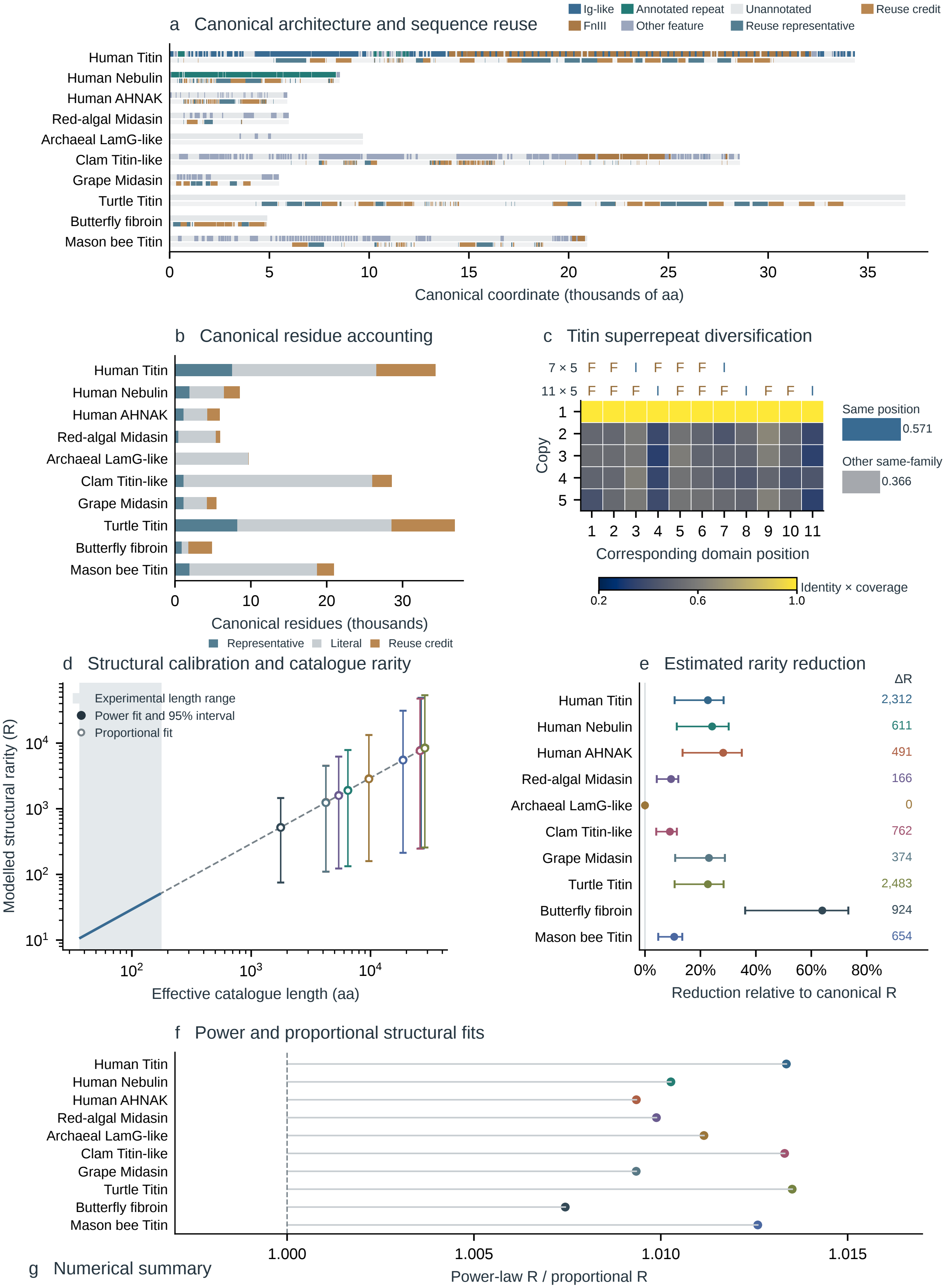


### g Numerical summary

| Protein | Length | Effective | Retained | Power R | Proportional R | 95% power interval |
|---|---:|---:|---:|---:|---:|---:|
| Human Titin | 34,350 | 26,569 | 77.3% | 7,877 | 7,773 | 249–48,895 |
| Human Nebulin | 8,525 | 6,464 | 75.8% | 1,911 | 1,891 | 133–7,845 |
| Human AHNAK | 5,890 | 4,231 | 71.8% | 1,249 | 1,238 | 110–4,519 |
| Red-algal Midasin | 5,973 | 5,412 | 90.6% | 1,599 | 1,583 | 123–6,226 |
| Archaeal LamG-like | 9,692 | 9,692 | 100.0% | 2,867 | 2,835 | 159–13,282 |
| Clam Titin-like | 28,580 | 26,014 | 91.0% | 7,712 | 7,611 | 247–47,579 |
| Grape Midasin | 5,487 | 4,223 | 77.0% | 1,247 | 1,235 | 110–4,508 |
| Turtle Titin | 36,880 | 28,528 | 77.4% | 8,459 | 8,346 | 257–53,605 |
| Butterfly fibroin | 4,892 | 1,767 | 36.1% | 521 | 517 | 75–1,456 |
| Mason bee Titin | 20,932 | 18,728 | 89.5% | 5,548 | 5,479 | 213–31,123 |
