## Supplementary Data and Computational Resources: Complete Open-Science Distribution (216 Datasets) for "Functional sparsity in protein sequence space across scales of molecular organisation": LICENSING.md

# Licensing and reuse

| Material | Licence | Scope |
|---|---|---|
| Original software | [MIT](LICENSES/MIT.txt) | Project-authored implementations, scripts, tests and compiled-tool source. The [root licence](LICENSE) carries the existing copyright notice for the original software. |
| Original datasets | [CC0 1.0 Universal](LICENSES/CC0-1.0.txt) | Original processed estimates, statistical results, calibration parameters and synthetic benchmarks, to the extent the authors and their institutions hold rights in those contributions. |
| Authored documentation and graphics | [CC BY 4.0 International](LICENSES/CC-BY-4.0.txt) | Original tutorials, documentation, figures and supplementary text. Attribute Haziq Moinudeen, Alp Duygu and Abdurrahman Naeemi, link to the source and licence, and indicate changes. |

These terms permit academic and commercial reuse, modification and redistribution. The [third-party notices](THIRD_PARTY_NOTICES.md) and [data licensing manifest](data_licensing.tsv) identify material subject to source terms. A mixed workbook or derived data package can contain several kinds of material. CC0 applies to the project's contribution, and source attribution and conditions continue to apply where required. The original experimental studies and resource providers remain the sources for their respective data.

The intended licence for the original manuscript and preprint is CC BY 4.0, subject to author approval and the applicable publication agreement. The software licence and the data dedication apply independently of the manuscript publication status.

Scientific citation is encouraged. Use the accompanying [citation metadata](CITATION.cff) and the version or commit you used. CC0 imposes no citation requirement. For rights queries about material outside the stated scope, contact haziq.moinudeen.25@ucl.ac.uk.
