## Supplementary Data and Computational Resources: Complete Open-Science Distribution (216 Datasets) for "Functional sparsity in protein sequence space across scales of molecular organisation": SUPPLEMENTARY_DATA_INDEX.md

# Supplementary data index

**Functional sparsity in protein sequence space across scales of molecular organisation**

**Haziq Moinudeen¹˒*, Alp Duygu², Abdurrahman Naeemi³**

¹ UCL Elizabeth Garrett Anderson Institute for Women's Health, 84–86 Chenies Mews, London WC1E 6HU, United Kingdom.

² UCL Department of Chemistry, Christopher Ingold Building, 20 Gordon Street, London WC1H 0AJ, United Kingdom.

³ Independent researcher.

\* Correspondence: haziq.moinudeen.25@ucl.ac.uk

[Supplementary Information](Supplementary_Information.pdf) · [Supplementary Methods](Supplementary_Methods.pdf) · [Figure legends](SUPPLEMENTARY_FIGURE_CAPTIONS.md) · [Scientific index](FINAL_SUPPLEMENTARY_INDEX.md) · [Field definitions and units](DATA_DICTIONARY.tsv)

The study contains 30 supplementary figure groups and 21 scientific supplementary table groups. This package redistributes 216 of the 219 datasets. Three source-record worksheets in data file 03 remain indexed for reconstruction. The source target sequence values in the S16 provenance sheet of file 04 are also omitted. [Source acquisition and reconstruction](RECOVERING_ASSAY_EXTRACTS.md)

Original data are CC0 1.0 and original figures and text are CC BY 4.0. Source material retains its own terms. The [licensing inventory](data_licensing.tsv) and [file-level sidecar](data_licensing.json) identify the applicable scopes. Use the [field dictionary](DATA_DICTIONARY.tsv) with the licensing inventory. Data file numbers identify delivery files. Cite the scientific table number when referring to an analysis. Use the [table-to-file and worksheet crosswalk](SUPPLEMENTARY_TABLE_TO_DATA_MAP.csv) to find individual datasets. Workbook Contents worksheets identify table groups, dimensions and source hashes. Exact decimal strings in workbooks can be parsed as decimals. Blank fields preserve the source missing-value convention.

| Data file | Scientific tables | Datasets |
|---|---|---:|
| [Supplementary_Data_01_Atlas_and_Positions.xlsx](Supplementary_Data/Supplementary_Data_01_Atlas_and_Positions.xlsx) | S1, S2, S3, S4, S5, S6, S7, S8, S9, S10, S11 | 20 |
| [Supplementary_Data_02_Position_Data.csv](Supplementary_Data/Supplementary_Data_02_Position_Data.csv) | S7 | 1 |
| [Supplementary_Data_03_Multisubstitution.xlsx](Supplementary_Data/Supplementary_Data_03_Multisubstitution.xlsx) | S12, S13, S14, S15 | 30 available, 3 held |
| [Supplementary_Data_04_Regional_Scaling.xlsx](Supplementary_Data/Supplementary_Data_04_Regional_Scaling.xlsx) | S16 | 33 |
| [Supplementary_Data_05_Site_Tolerance.csv](Supplementary_Data/Supplementary_Data_05_Site_Tolerance.csv) | S16 | 1 |
| [Supplementary_Data_06_Within_Assay_Rarity_Draws.csv](Supplementary_Data/Supplementary_Data_06_Within_Assay_Rarity_Draws.csv) | S16 | 1 |
| [Supplementary_Data_07_Comparative_and_Calibration.xlsx](Supplementary_Data/Supplementary_Data_07_Comparative_and_Calibration.xlsx) | S17, S18 | 19 |
| [Supplementary_Data_08_Coordinates_and_Phase.xlsx](Supplementary_Data/Supplementary_Data_08_Coordinates_and_Phase.xlsx) | S19 | 50 |
| [Supplementary_Data_09_Directional_Departures.xlsx](Supplementary_Data/Supplementary_Data_09_Directional_Departures.xlsx) | S20 | 25 |
| [Supplementary_Data_10_Repeat_Validation.xlsx](Supplementary_Data/Supplementary_Data_10_Repeat_Validation.xlsx) | S21 | 35 |
| [Supplementary_Data_11_Unified_Sequence_Candidates.csv](Supplementary_Data/Supplementary_Data_11_Unified_Sequence_Candidates.csv) | S21 | 1 |
