## Supplementary Data and Computational Resources: Complete Open-Science Distribution (216 Datasets) for "Functional sparsity in protein sequence space across scales of molecular organisation": THIRD_PARTY_NOTICES.md

# Third-party sources and notices

| Source | Verified scope and treatment |
|---|---|
| ProteinGym | The upstream code carries [MIT](LICENSES/ProteinGym-MIT.txt). The [AWS ProteinGym dataset listing](https://registry.opendata.aws/proteingym/) also lists MIT for that distribution. The frozen v1.1 substitution archive and v1.3 metadata are separate versioned inputs. The listing does not establish the terms for each original assay or for the exact legacy individual-record extracts. Use the verified download and snapshot checksums. |
| Original DMS measurements | Cite the original study as recorded in the assay-level atlas, including Sarkisyan et al. for avGFP, Chen et al. for CreiLOV and the original TEM-1, VIM-2 and stability studies where relevant. Access to an article or supplement does not itself convey a universal right to redistribute archival extracts. The public workbook retains aggregated results and omits three individually measured or labelled example datasets pending source clearance. |
| RefSeq | NCBI places no restrictions of its own on molecular data distribution and distinguishes US government works from material in which submitters retain rights. The release provides versioned accession and assembly manifests, factual annotations and original computed results. No bulk raw proteome collection is included. Credit NCBI RefSeq and the source records. [NCBI policy](https://www.ncbi.nlm.nih.gov/home/about/policies/) · [RefSeq accession and citation guidance](https://www.ncbi.nlm.nih.gov/books/NBK50679/) |
| UniProt | UniProt data are provided under CC BY 4.0. For reused annotations or sequence excerpts, credit the UniProt Consortium, identify the accession and version where supplied, link the licence, and describe slicing, normalisation or other changes. The CC0 dedication covers original computed fields only. [UniProt terms](https://www.uniprot.org/help/license) · [Named graph licence](https://sparql.uniprot.org/.well-known/void) |
| Structural and domain annotations | The wwPDB archive applies CC0 1.0 to its data files. Structural coordinates remain at their sources. The supplement carries study-generated comparisons, accession and domain identifiers, and selected factual annotation fields. Cite the corresponding source entries when using them. [wwPDB usage policy](https://www.wwpdb.org/about/usage-policies) · [InterPro and PANTHER data terms](https://www.ebi.ac.uk/interpro/about/licence/) |
| Figures | The eight standalone figures are study-generated plots. Supplementary figures plot computed results or selected published factual observations with the source attribution in the scientific documents. The licence on the study's visualisation does not apply to incorporated source data. |
| External software | Wheels obtain NumPy, pandas and SciPy as dependencies. Optional analysis and sequence tools are separately installed, including Biopython, Parasail, Numba and pydivsufsort. The package ships the original C++ Re-Pair implementation, with no external shared-library binary. [Parasail notice and citation](https://github.com/jeffdaily/parasail/blob/master/LICENSE.md) · [Biopython notice](https://biopython.org/wiki/License) · [pydivsufsort source and licence](https://github.com/louisabraham/pydivsufsort) · [Numba source and licence](https://github.com/numba/numba) |

The [data acquisition and reconstruction notes](RECOVERING_ASSAY_EXTRACTS.md) identify the held extracts, original assay sources and runnable workflows. The [data licensing manifest](data_licensing.tsv) records the applicable scope by dataset.
