## Supplementary figures and images for "Functional sparsity in protein sequence space across scales of molecular organisation"

### Figure_01.pdf

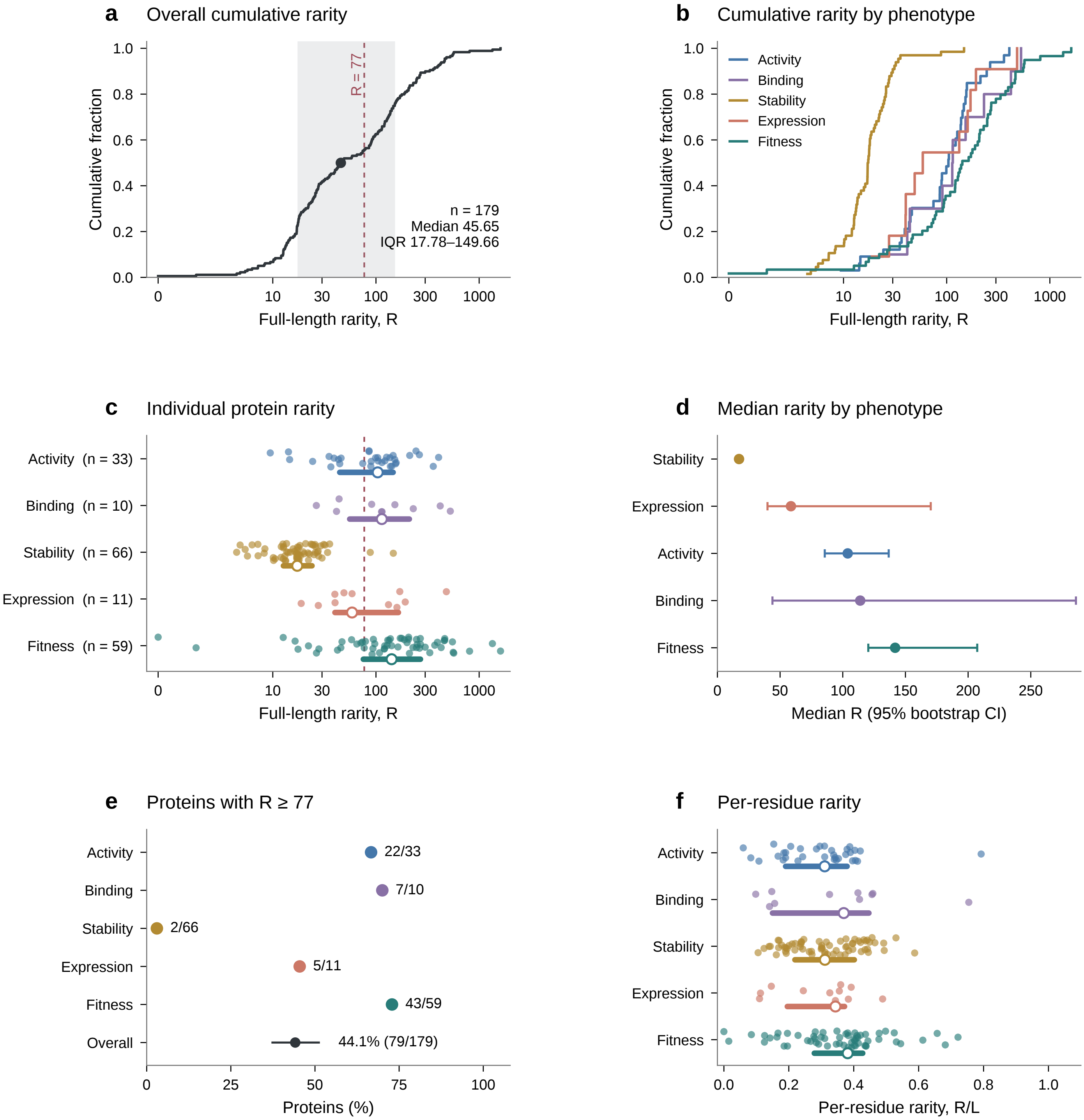

a Overall cumulative rarity
Cumulative fraction
0.0 0.2 0.4 0.6 0.8 1.0
R = 77
n = 179
Median 45.65
IQR 17.78–149.66
0 10 30 100 300 1000
Full-length rarity, R

b Cumulative rarity by phenotype
Cumulative fraction
0.0 0.2 0.4 0.6 0.8 1.0
Activity
Binding
Stability
Expression
Fitness
0 10 30 100 300 1000
Full-length rarity, R

c Individual protein rarity
Activity (n = 33)
Binding (n = 10)
Stability (n = 66)
Expression (n = 11)
Fitness (n = 59)
0 10 30 100 300 1000
Full-length rarity, R

d Median rarity by phenotype
Stability
Expression
Activity
Binding
Fitness
0 50 100 150 200 250
Median R (95% bootstrap CI)

e Proteins with R ≥ 77
Activity 22/33
Binding 7/10
Stability 2/66
Expression 5/11
Fitness 43/59
Overall 44.1% (79/179)
0 25 50 75 100
Proteins (%)

f Per-residue rarity
Activity
Binding
Stability
Expression
Fitness
0.0 0.2 0.4 0.6 0.8 1.0
Per-residue rarity, R/L

### Figure_02.pdf

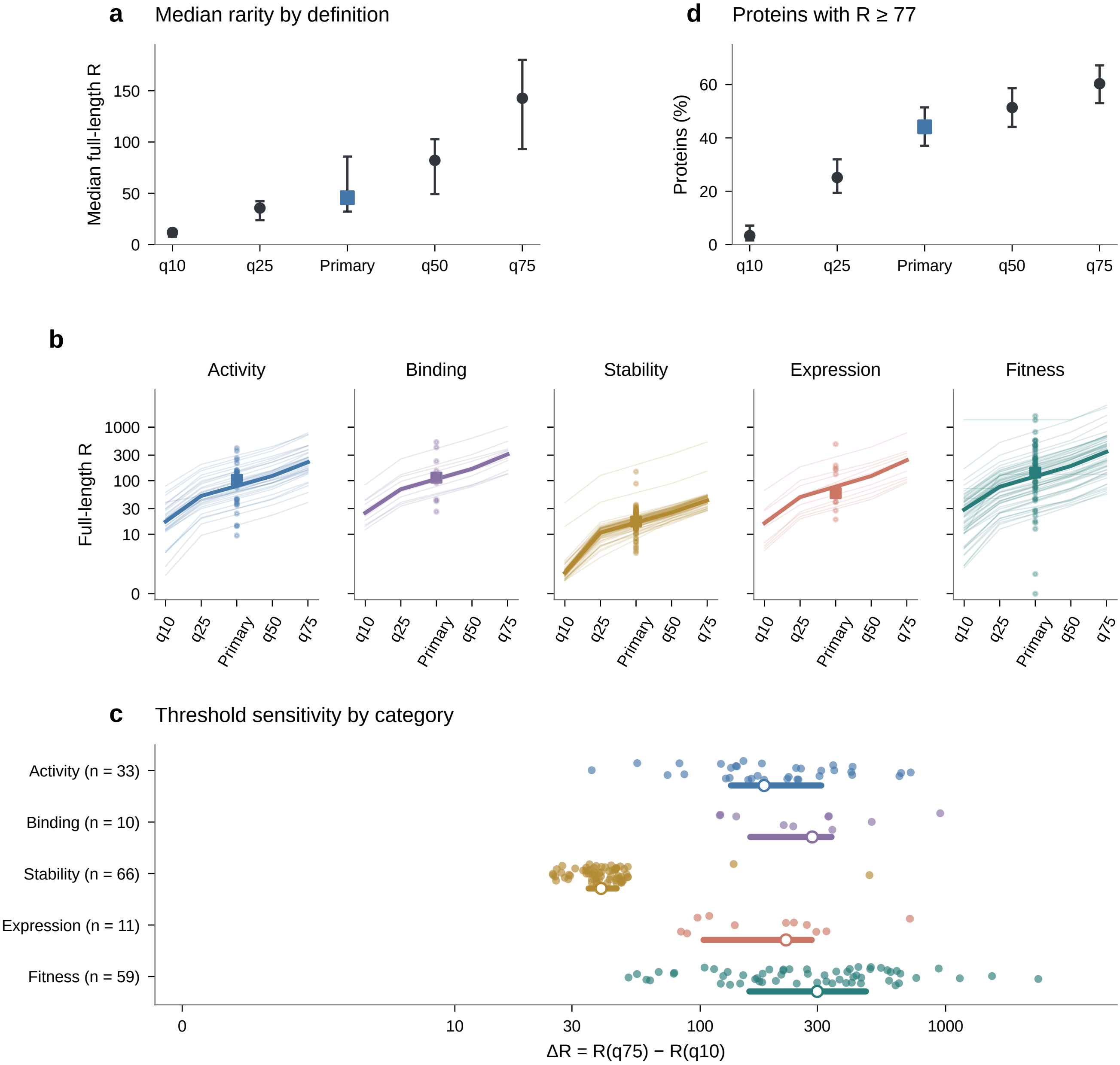

a Median rarity by definition
Median full-length R
0
50
100
150
q10
q25
Primary
q50
q75
d Proteins with R ≥ 77
Proteins (%)
0
20
40
60
q10
q25
Primary
q50
q75
b
Activity
Binding
Stability
Expression
Fitness
Full-length R
1000
300
100
30
10
0
q10
q25
Primary
q50
q75
q10
q25
Primary
q50
q75
q10
q25
Primary
q50
q75
q10
q25
Primary
q50
q75
q10
q25
Primary
q50
q75
c Threshold sensitivity by category
Activity (n = 33)
Binding (n = 10)
Stability (n = 66)
Expression (n = 11)
Fitness (n = 59)
0
10
30
100
300
1000
ΔR = R(q75) − R(q10)

### Figure_03.pdf

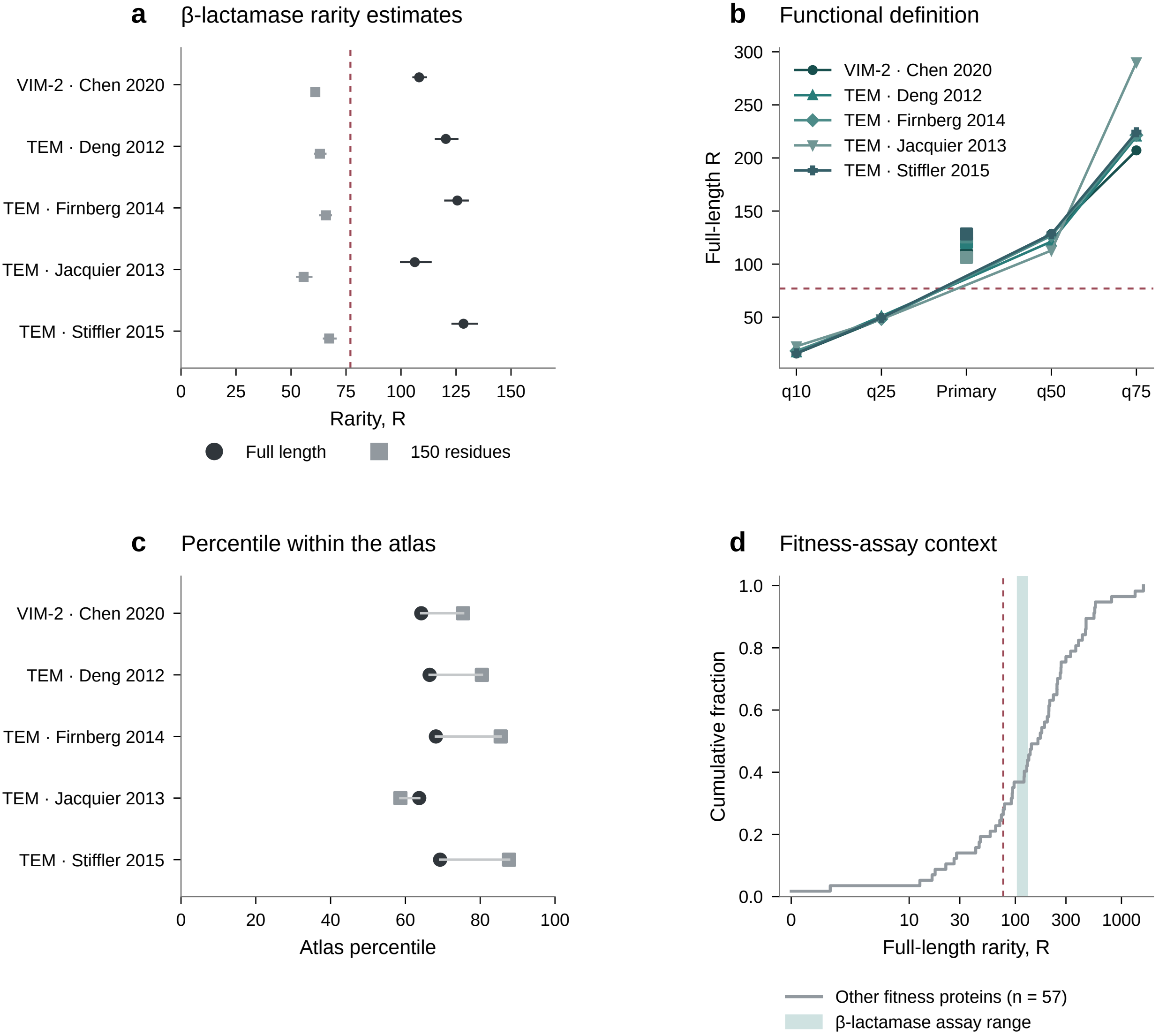

a β-lactamase rarity estimates
VIM-2 · Chen 2020
TEM · Deng 2012
TEM · Firnberg 2014
TEM · Jacquier 2013
TEM · Stiffler 2015
0 25 50 75 100 125 150
Rarity, R
Full length
150 residues
b Functional definition
Full-length R
300
250
200
150
100
50
VIM-2 · Chen 2020
TEM · Deng 2012
TEM · Firnberg 2014
TEM · Jacquier 2013
TEM · Stiffler 2015
q10 q25 Primary q50 q75
c Percentile within the atlas
VIM-2 · Chen 2020
TEM · Deng 2012
TEM · Firnberg 2014
TEM · Jacquier 2013
TEM · Stiffler 2015
0 20 40 60 80 100
Atlas percentile
d Fitness-assay context
Cumulative fraction
1.0
0.8
0.6
0.4
0.2
0.0
0 10 30 100 300 1000
Full-length rarity, R
Other fitness proteins (n = 57)
β-lactamase assay range

### Figure_04.pdf

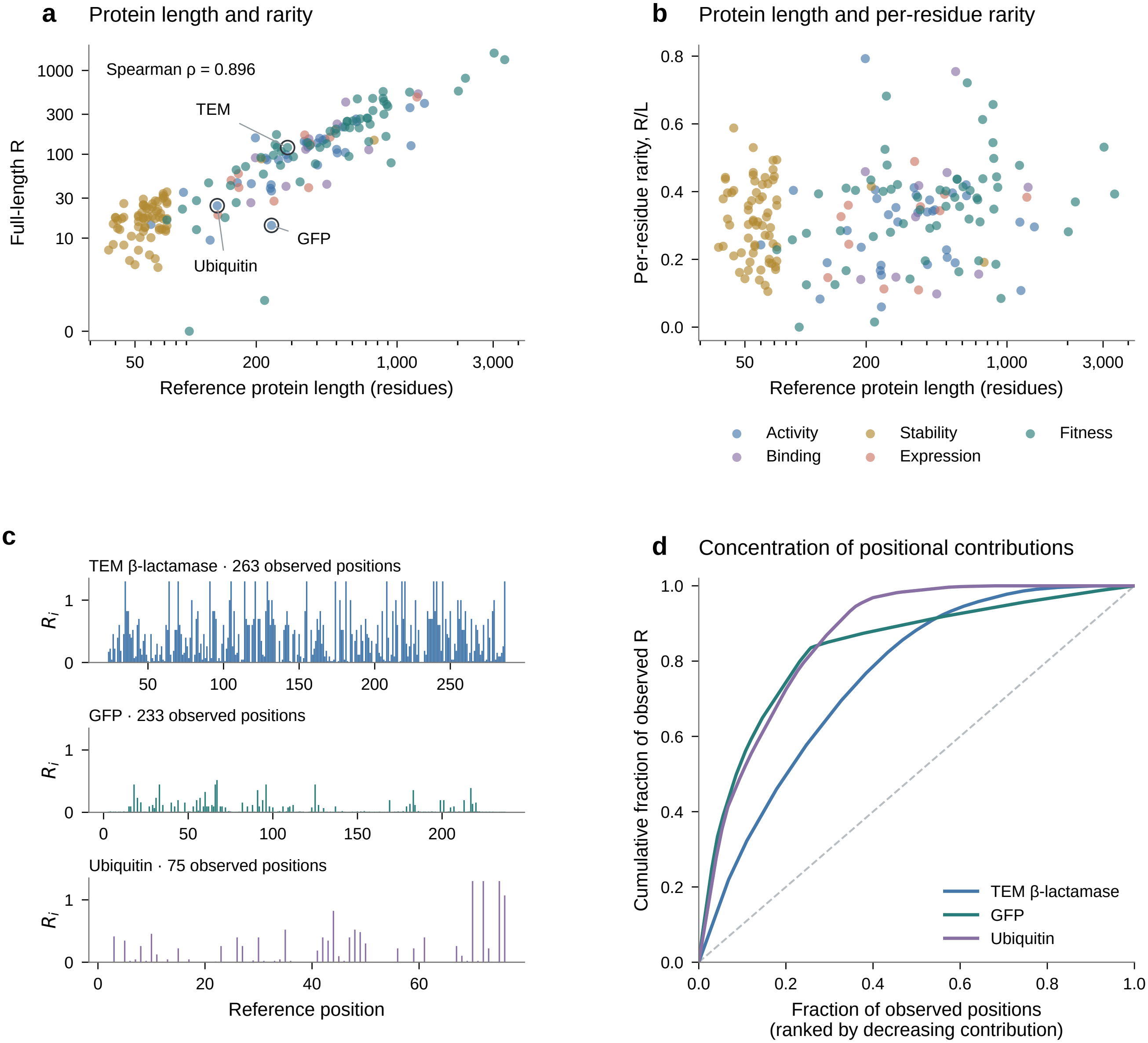

a Protein length and rarity
Spearman ρ = 0.896
TEM
GFP
Ubiquitin
Full-length R
1000
300
100
30
10
0
50
200
1,000
3,000
Reference protein length (residues)
b Protein length and per-residue rarity
Per-residue rarity, R/L
0.8
0.6
0.4
0.2
0.0
50
200
1,000
3,000
Reference protein length (residues)
Activity
Binding
Stability
Expression
Fitness
c
TEM β-lactamase · 263 observed positions
$R_i$
1
0
50
100
150
200
250
GFP · 233 observed positions
$R_i$
1
0
0
50
100
150
200
Ubiquitin · 75 observed positions
$R_i$
1
0
0
20
40
60
Reference position
d Concentration of positional contributions
Cumulative fraction of observed R
1.0
0.8
0.6
0.4
0.2
0.0
0.0
0.2
0.4
0.6
0.8
1.0
TEM β-lactamase
GFP
Ubiquitin
Fraction of observed positions
(ranked by decreasing contribution)

### Figure_05.pdf

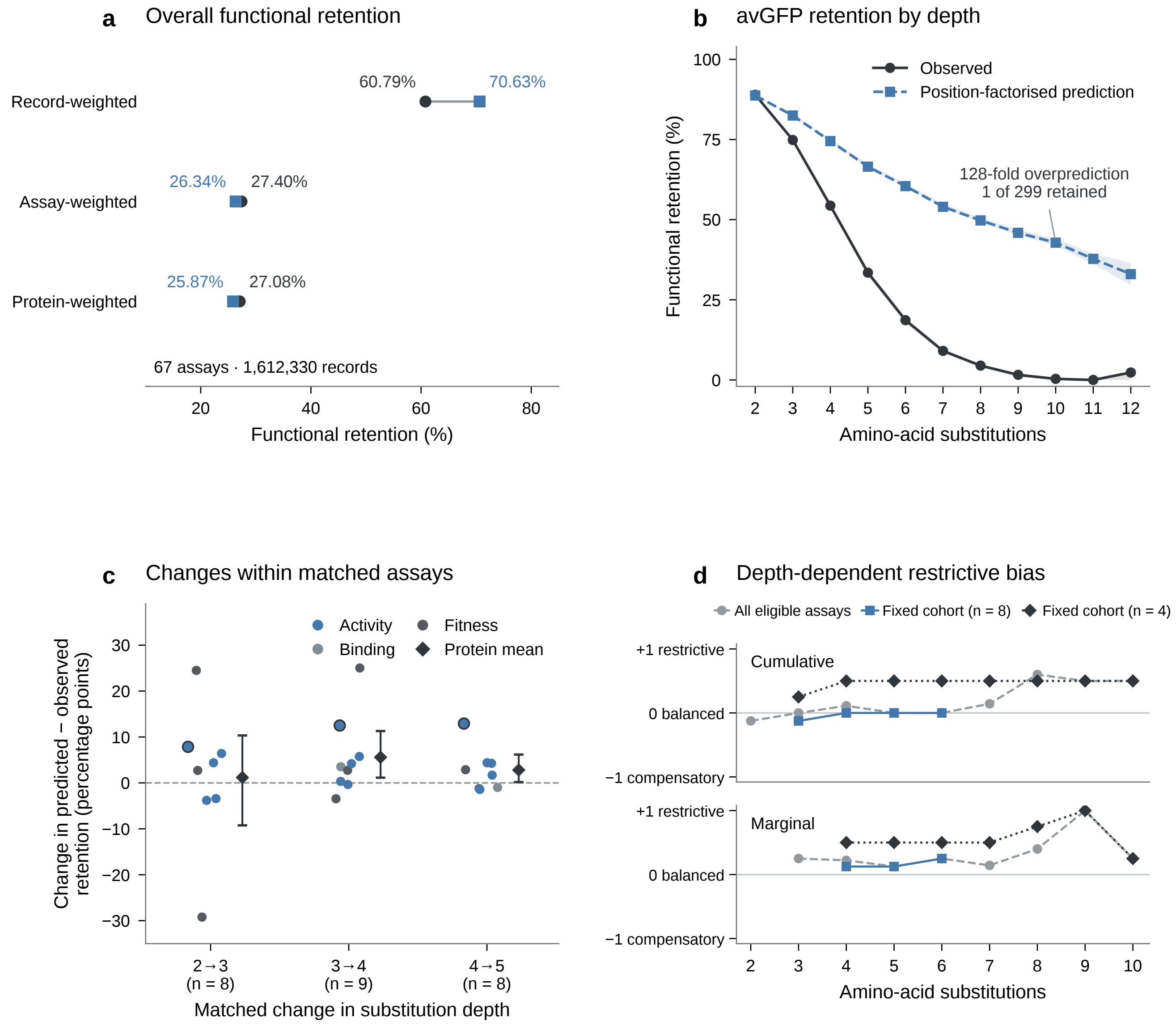

a Overall functional retention
Record-weighted
60.79%
70.63%
Assay-weighted
26.34%
27.40%
Protein-weighted
25.87%
27.08%
67 assays · 1,612,330 records
20 40 60 80
Functional retention (%)
b avGFP retention by depth
Observed
Position-factorised prediction
128-fold overprediction
1 of 299 retained
Functional retention (%)
100
75
50
25
0
2 3 4 5 6 7 8 9 10 11 12
Amino-acid substitutions
c Changes within matched assays
Activity
Binding
Fitness
Protein mean
Change in predicted − observed retention (percentage points)
30
20
10
0
−10
−20
−30
2→3 (n = 8)
3→4 (n = 9)
4→5 (n = 8)
Matched change in substitution depth
d Depth-dependent restrictive bias
All eligible assays
Fixed cohort (n = 8)
Fixed cohort (n = 4)
Cumulative
+1 restrictive
0 balanced
−1 compensatory
Marginal
+1 restrictive
0 balanced
−1 compensatory
2 3 4 5 6 7 8 9 10
Amino-acid substitutions

### Figure_06.pdf

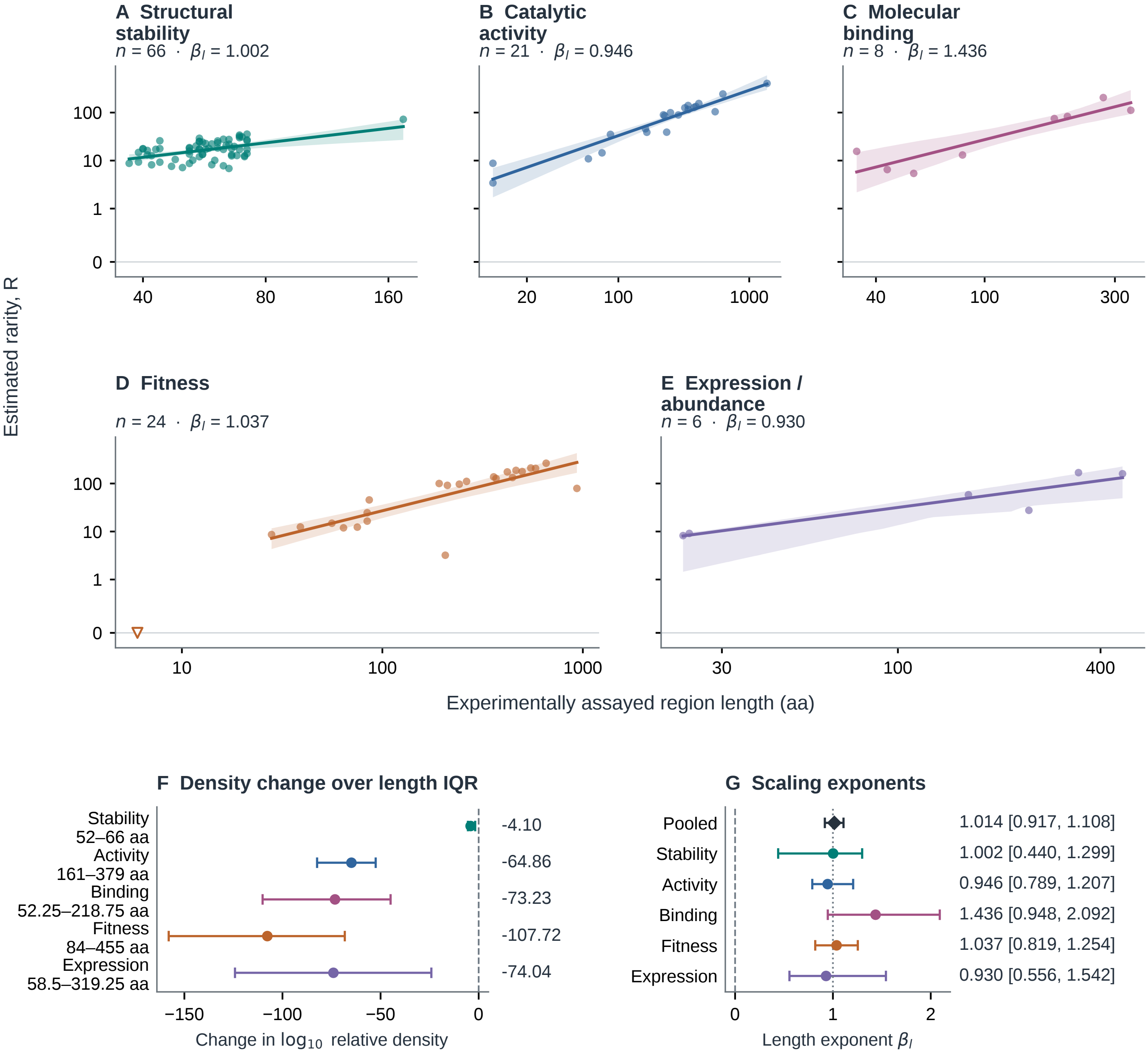

Estimated rarity, R
A Structural stability
$n$ = 66 · $\beta_l$ = 1.002
100
10
1
0
40
80
160
B Catalytic activity
$n$ = 21 · $\beta_l$ = 0.946
20
100
1000
C Molecular binding
$n$ = 8 · $\beta_l$ = 1.436
40
100
300
D Fitness
$n$ = 24 · $\beta_l$ = 1.037
100
10
1
0
10
100
1000
E Expression / abundance
$n$ = 6 · $\beta_l$ = 0.930
30
100
400
Experimentally assayed region length (aa)
F Density change over length IQR
Stability 52–66 aa
-4.10
Activity 161–379 aa
-64.86
Binding 52.25–218.75 aa
-73.23
Fitness 84–455 aa
-107.72
Expression 58.5–319.25 aa
-74.04
−150
−100
−50
0
Change in $\log_{10}$ relative density
G Scaling exponents
Pooled
1.014 [0.917, 1.108]
Stability
1.002 [0.440, 1.299]
Activity
0.946 [0.789, 1.207]
Binding
1.436 [0.948, 2.092]
Fitness
1.037 [0.819, 1.254]
Expression
0.930 [0.556, 1.542]
0
1
2
Length exponent $\beta_l$
